# NFE2L1/Nrf1 promotes ferroptosis resistance in pancreatic acinar cells during pancreatitis by regulating glutathione synthesis

**DOI:** 10.64898/2026.12.21.775862

**Authors:** Zhe Cao, Benjamin P. Garfinkel, Jessica E. Freed, Ezgi S. Karabulut, Andrea C. Blotta, Skylar Karzhevsky, Grace Y. Lee, Yanshan Liang, Shijun Deng, Feidi Chen, Osman H. Yilmaz, Karen E. Inouye, Sheng Tony Hui, Gökhan S. Hotamışlıgil

## Abstract

Pancreatic acinar cells (PACs) sustain extreme biosynthetic demands that can impose chronic proteotoxic and oxidative challenges, and failure to adapt to these stresses drives pancreatitis. Here, we identify NFE2L1, an endoplasmic reticulum-resident transcription factor, as a physiologically activated adaptive stress-response factor in PACs. NFE2L1 undergoes proteolytic activation during feeding and pancreatic injury, and is indispensable for safeguarding the integrity of the exocrine pancreas against ferroptotic stress. Mechanistically, NFE2L1 drives a glutathione biosynthetic program that restrains lipid peroxidation in PACs. Lipid peroxidation activates NFE2L1 independently of proteasomal inhibition, and NFE2L1 deficiency sensitizes PACs to ferroptosis and exacerbates pancreatitis, whereas NFE2L1 reconstitution confers protection in multiple experimental models. Importantly, levels of NFE2L1 and its downstream effector GCLC are reduced in human pancreatitis samples, and reconstitution of NFE2L1 in a preclinical model carrying the human *CPA1* N256K hereditary pancreatitis mutation preserves acinar integrity and limits inflammation. Together, these findings establish the NFE2L1-GCLC-glutathione axis as a critical adaptive ferroptosis-defense pathway in the exocrine pancreas, which presents translational opportunities.

**Graphic abstract:** 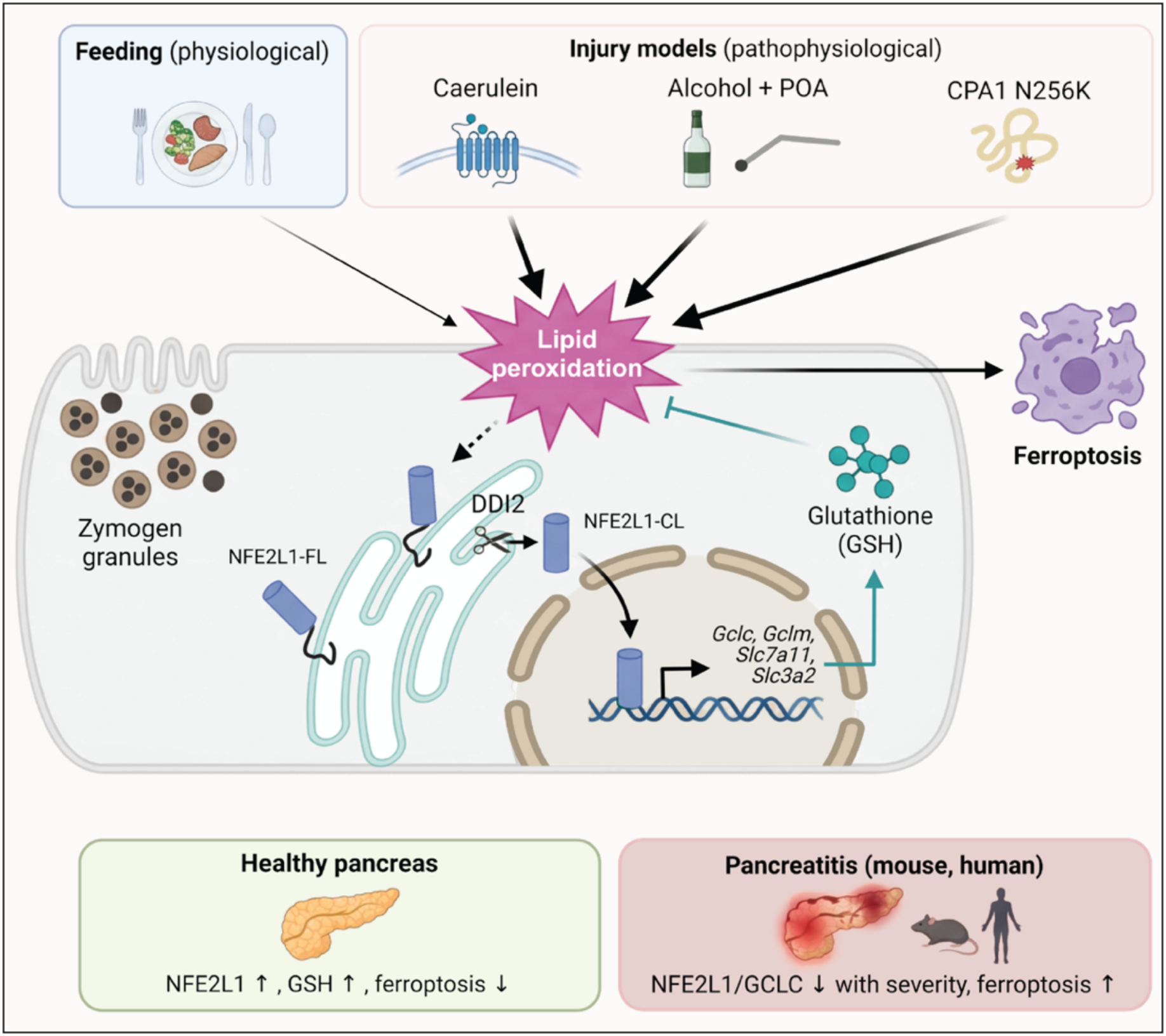

## Introduction

PACs are among the most biosynthetically active cells in the body, secreting up to 20 grams of digestive enzymes every day in response to feeding (1). Inherent to this extreme physiology, PACs are constantly challenged by oxidative and proteotoxic stress from high metabolic demands. Under conditions of unresolvable stress, PAC integrity fails, triggering inflammation of the exocrine pancreas and the development of pancreatitis. Pancreatitis is a debilitating condition with no curative treatment, and its acute form (AP) is the leading gastrointestinal cause of hospitalization in the United States (2–4), with approximately 20-30% of patients developing concomitant multiple organ failure that substantially increases mortality (5–7). Recurring or hereditary forms progress to chronic pancreatitis (CP), which frequently leads to exocrine insufficiency, type 3c diabetes, and markedly increased risk of pancreatic ductal adenocarcinoma (PDAC) (8). As such, sustaining the integrity of PACs is crucial not only for fulfilling their digestive functions, but also for averting pancreatic diseases and their associated short- and long-term complications.

The integrity of PACs relies largely on adaptive pathways in the endoplasmic reticulum (ER) that defend against proteotoxicity, oxidative stress, lipid imbalance, and inflammation following postprandial challenges and pancreatic injuries (9–14). One component of the ER adaptive pathways is the unfolded protein response (UPR). Evidence from preclinical and human pancreatitis studies suggests that failure to activate major branches of the UPR or sustained activation of the UPR (ER stress and dysfunction) may contribute to apoptosis-induced death of PACs and progression of pancreatic inflammation (15–21). However, canonical UPR and ER stress-induced apoptosis alone do not explain the complete spectrum for the pathogenesis of pancreatitis (22, 23), underscoring the need to explore additional mechanisms. Recent studies suggest that ferroptosis, a form of non-apoptotic cell death driven by iron-dependent lipid peroxidation, contributes to the severity and progression of experimental pancreatitis (24, 25). The principal cellular defense against ferroptosis relies on a key antioxidant, glutathione (GSH), and GSH peroxidase 4 (GPX4), which together detoxify lipid peroxides before they reach cytotoxic levels (26). However, what transcriptional programs govern ferroptosis resistance in PACs, and whether they can be physiologically regulated and therapeutically leveraged, remain largely unknown.

NFE2L1 (also known as Nrf1), an ER-resident transcription factor, has been shown to facilitate adaptation to severe metabolic stress in two circumstances where the canonical UPR is insufficient: cholesterol overload in the liver (27), and cold exposure in brown adipose tissue (28). Unlike its cytoplasmic paralog NFE2L2/Nrf2, NFE2L1 is synthesized as an ER membrane protein and requires post-translational processing, including NGLY1-mediated deglycosylation and DDI2-mediated proteolytic cleavage, to acquire transcriptional activity (29–33). Of note, NFE2L1 globally regulates expression of proteasomal subunits (29, 31, 34–36), which constitutes the terminal machinery for the disposal of misfolded proteins. NFE2L1 also sustains redox balance by mediating expression of antioxidant genes, especially those critical for the synthesis and action of GSH (37, 38). Consistent with these functions, NFE2L1 promotes organismal fitness across species and protects multiple mammalian tissues against metaflammation and injury (39–45). Recent studies have also implicated NFE2L1 in defending cancer cells against pharmacologically induced ferroptosis (46, 47). Nevertheless, whether NFE2L1 is engaged by physiological stressors in vivo, how its activation is regulated outside the context of proteasome inhibition, and whether it serves as an endogenous ferroptosis-defense mechanism in primary non-transformed cells remain unclear.

Here, we identify NFE2L1 as a previously unrecognized factor that safeguards PAC integrity. We show that NFE2L1 is activated in postprandial PACs and becomes functionally indispensable under pathophysiological stress. Using rigorously optimized genetic loss- and gain-of-function models, we demonstrate that NFE2L1 limits pancreatic injury, inflammatory infiltration, acinar-to-ductal metaplasia (ADM), and fibrosis across multiple independent models of pancreatitis. Mechanistically, NFE2L1 transcriptionally drives a GSH-synthesis program in PACs that suppresses lipid peroxidation during pancreatitis. Pharmacological induction of lipid peroxidation activates NFE2L1 independently of proteasomal inhibition, and NFE2L1 selectively protects PACs against ferroptotic death in a GSH-dependent manner. NFE2L1 and its downstream effector GCLC are reduced in human pancreatitis samples, supporting the clinical relevance of this pathway. Moreover, NFE2L1 reconstitution in a preclinical mouse model carrying the pancreatitis-associated human CPA1 N256K mutation provided both preventive protection before disease onset and therapeutic benefit after disease establishment. Together, these findings establish the NFE2L1-GCLC-GSH axis as a critical adaptive program in PACs and provide a mechanistic rationale for targeting this pathway in pancreatitis and its downstream complications.

## Results

### Postprandial activation of NFE2L1 in pancreatic acinar cells

NFE2L1 mobilizes transcriptional defense programs in response to proteotoxicity, oxidative stress, and metabolic challenges (38, 48). Yet, its regulation in physiological settings, beyond the well-characterized bounce-back response to pharmacological proteasome inhibition, remains largely unexplored. Here, we focused on PAC, a unique cell type constantly challenged by the extreme synthetic and secretory demands for excessive quantities of digestive enzyme production. After a 16-hour overnight fast, NFE2L1 in the bulk pancreas was primarily retained in its full-length (FL), ER-anchored glycosylated form (Figure 1A). Upon refeeding, its N-terminally cleaved, transcriptionally active form (CL) progressively accumulated, peaking at 4 hours (Figure 1A). This accumulation was not attributable to changes in *Nfe2l1* gene expression, confirming post-translational regulation (Figure 1B). In contrast, expression of proteasomal subunit genes (*Psma1*, *Psmc6*, *Psmd1*), which are canonical transcriptional targets of NFE2L1, was significantly induced (Figure 1B), supporting increased transcription activity. Caspase-like and trypsin-like proteasomal activities were also increased in the pancreas following refeeding (Figures S1D-E). Subcellular fractionation revealed NFE2L1-CL translocation to the nucleus upon refeeding, which was detectable at 2 hours but markedly increased by 4 hours post-refeeding (Figures 1C, S1B-C). Immunofluorescence staining of pancreatic sections showed prominent nuclear NFE2L1 signal in wild-type PACs upon refeeding (Figure 1D). This staining was further enhanced in PAC-specific *Nfe2l1* overexpressing (*Nfe2l1*^PAC^ Tg) acinar cells, whereas absent in PAC-specific *Nfe2l1* knockout (*Nfe2l1*^PAC^ KO) cells, supporting antibody specificity (Figure 1D).

**Figure 1.**
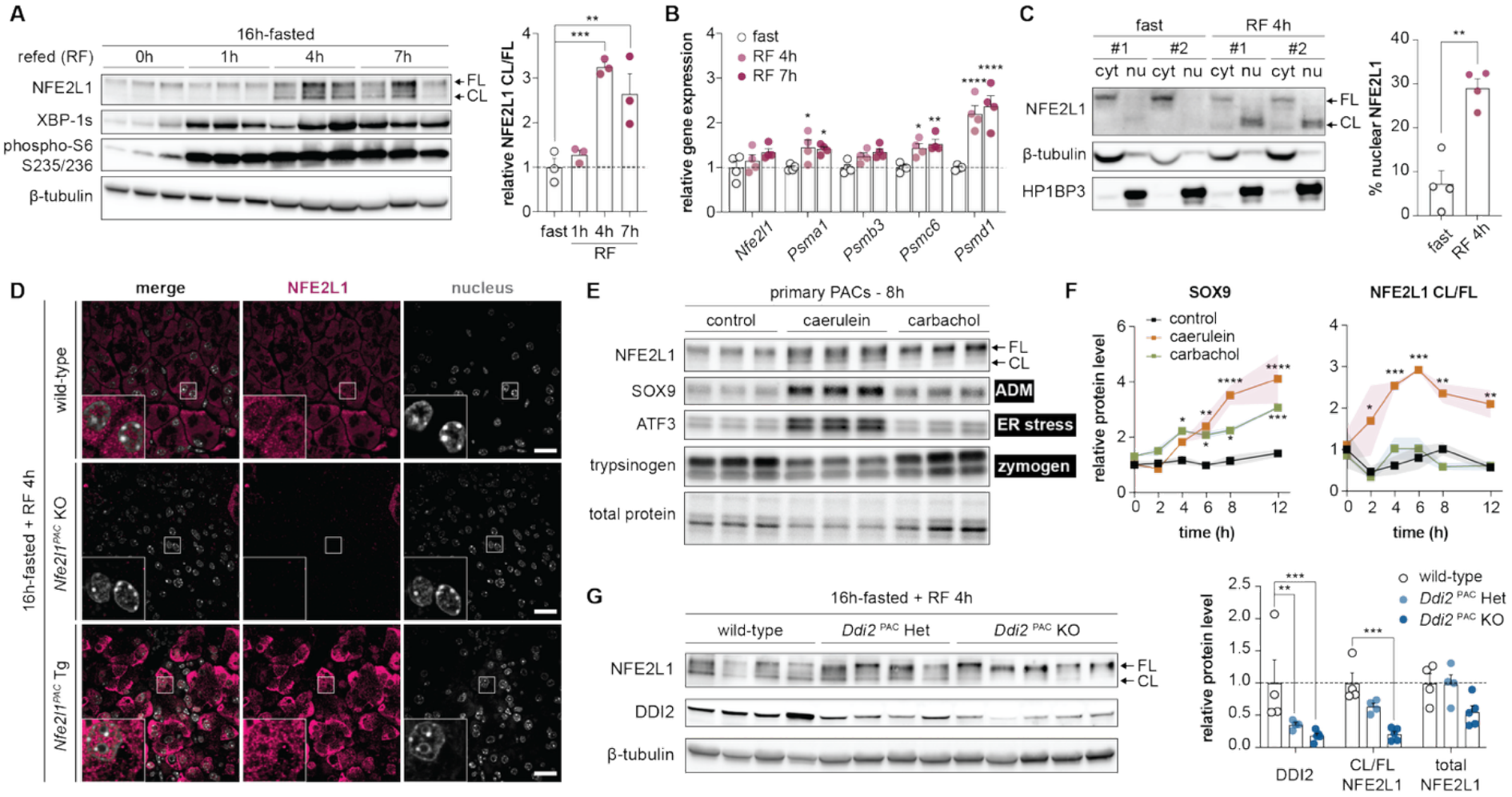
NFE2L1 is proteolytically activated in postprandial pancreas. (**A**) Immunoblot analysis in pancreatic lysates from 16h-fasted or refed mice. Densitometries of the CL/FL ratio of NFE2L1 were shown on the right. Normalized values were shown as fold change to the mean of fasted controls. *n* = 3. (**B**) Gene expression analysis of *Nfe2l1* and a subset of proteasomal subunit genes in pancreatic lysates. Expression levels were shown as the fold change to the mean of fasted controls. *n* = 4. (**C**) Immunoblot analysis of cytosolic (cyt) and nuclear (nu) fractions from pancreata of fasted or refed mice, with β-tubulin used as the cytosolic marker, and heterochromatin protein 1 binding protein 3 (HP1BP3) as the nuclear marker. Densitometric analysis of nuclear NFE2L1 displayed on the right, shown as the percentage to total NFE2L1. *n* = 4. Unpaired two-tailed Welch’s t-test was performed. (**D**) Immunofluorescence staining of pancreatic sections from wild-type, PAC-specific *Nfe2l1* knockout (KO) and *Nfe2l1* overexpression (Tg) mice, prepared as in **Fig. S2**(**A-B**) except that all mice received two injections of tamoxifen (5mg/kg). Sections were stained with rabbit anti-NFE2L1 antibodies and Alexa Fluor 647-conjugated secondary antibodies (magenta), and nuclei were stained with Hoechst 33342 (grey). Scale bar, 20 µm. (**E**) Immunoblot analysis of primary PACs treated with DMSO (control), 1 µM caerulein, or 10 µM carbachol for 8h. Treatment conditions were optimized based on **Fig. S1**(**F-J**). ADM, acinar-to-ductal metaplasia. (**F**) Densitometry of SOX9 and NFE2L1 CL/FL for the time course in **Fig. S1G**. Levels were shown as the fold change to the mean of 0h control group. *n* = 2. Dots indicate mean values and shaded regions represent SEM. (**G**) As in (**A**), but with pancreatic lysates from wild-type, PAC-specific *Ddi2* heterozygous (Het), and KO mice upon two injections of tamoxifen (5mg/kg). Densitometric analysis was shown on the right as the fold change to the mean of wild-type controls. *n* = 4-5. For all bar charts, two-way ANOVA with Dunnett’s multiple comparisons test were performed, unless otherwise indicated. For Western blot showing NFE2L1 in this figure and all subsequent ones, arrows indicate the full-length (FL) ER-anchor and the cleaved (CL) transcriptionally active form of NFE2L1.

In line with known adaptive challenges in postprandial pancreas, refeeding elicited a broad transcriptional response in PACs, including several UPR (*Atf3*, *Ddit3*/Chop*, Trib3*, *Hspa5*/BiP) and oxidative stress markers (*Slc7a11*, *Chac1*, *Hmox1*, *Tfrc*), all of which progressively increased over the refeeding time course (Figure S1A). In contrast, autophagy-related genes, including *Sqstm1*, *Atg5*, and *Atg7*, were not significantly regulated (Figure S1A). Postprandial activation of NFE2L1 occurred shortly after phosphorylation of the ribosomal protein S6, indicative of anabolic protein synthesis priming; and coincided with induction and nuclear translocation of XBP-1s and ATF4, which are canonical markers of UPR activation (Figures 1A, S1B).

To dissect which physiological cue activates NFE2L1 in PACs, we examined ex vivo cultured primary PACs stimulated with secretagogues that mimic key postprandial signals. Caerulein, a cholecystokinin-8 analog that drives digestive enzyme secretion, promoted the time-dependent accumulation of NFE2L1-CL and induction of ATF3 (Figures 1E-F, S1G-H), a transcriptional repressor induced downstream of the integrated stress response (ISR) and a sensitive marker of pancreatitis-associated ER stress (21). In contrast, carbachol, an acetylcholine analog, increased NFE2L1-FL without promoting its cleavage (Figures 1E-F, S1G-H). Both caerulein and carbachol stimulated amylase secretion and increased expression of SOX9, a marker of ADM (49), though to varying degrees, confirming their efficacy as secretagogues at the doses employed (Figures 1E-F, S1F-G, S1I). Caerulein, but not carbachol, further induced IL-6 secretion into the conditioned medium beginning at 8 hours, indicative of an inflammatory response following supraphysiological secretagogue stimulation (Figure S1J).

The proteolytic cleavage of NFE2L1-FL into its CL form is canonically executed by an aspartyl protease DDI2 after NFE2L1 is retrotranslocated from the ER and deglycosylated by NGLY1 (29, 30). To determine whether DDI2-mediated cleavage underlies postprandial NFE2L1 activation in PACs, we generated PAC-specific *Ddi2* heterozygous and knockout mice. PAC-specific *Ddi2* ablation markedly impaired the accumulation of NFE2L1-CL upon refeeding, whereas the total NFE2L1 levels were not significantly altered (Figure 1G). The residual DDI2 signals detected in pancreatic lysates of *Ddi2*^PAC^ KO likely reflect DDI2 expression in non-acinar pancreatic cell types (Figure 1G). Taken together, these findings establish that PACs engage NFE2L1 as part of their postprandial adaptive response, and represent a rare but robust physiological model of endogenous NFE2L1 activation.

### Validation and baseline characterization of PAC-specific NFE2L1 loss- and gain-of-function mouse models

To investigate *bona fide* functions of NFE2L1 specifically in PACs, we crossed mice harboring floxed alleles of *Nfe2l1*, engineered in our lab (27, 28), with a tamoxifen-inducible Cre transgene driven by the *Cela1* promoter (*Tg[Cela1-cre/ERT]*) (50). To complement this conditional loss-of-function (*Nfe2l1*^PAC^ KO) model, we also constructed a new gain-of-function knock-in mouse line in which *Nfe2l1* cDNA was inserted into the *Rosa26* safe harbour locus under the control of a doxycycline-inducible Tet-on promoter, with a floxed stop cassette inserted upstream of the coding sequence (Figure S2A). When bred into the *Nfe2l1 fl/fl*;*Tg(Cela1-cre/ERT)* background and administered both tamoxifen and doxycycline, this model enables PAC-specific deletion of endogenous NFE2L1 and inducible reconstitution of transgenic NFE2L1 expression (*Nfe2l1*^PAC^ Tg) (Figures S2A-B).

During model characterization, we found intraperitoneal administration of the standard tamoxifen protocol (3 × 100 mg/kg) to *Tg(Cela1-cre/ERT)* mice induced pancreatic pathology, including a near two-fold reduction in pancreas mass (Figures S2C). As nearly identical pancreatic pathology was observed in *Tg(Cela1-cre/ERT)*-only mice not carrying the floxed *Nfe2l1* allele, we concluded that this phenotype reflect tamoxifen-CreERT toxicity rather than NFE2L1 deficiency (Figures S2B-C). These findings reveal a previously underappreciated tamoxifen-CreERT toxicity in the exocrine pancreas that could confound the interpretation of PAC-specific genetic studies. To eliminate potential tamoxifen-CreERT toxicity, we systematically titrated the tamoxifen dose and subsequently adopted a regimen of 2 × 5 mg/kg for all in vivo studies, representing a 30-fold reduced exposure. At this dose, pancreatic NFE2L1 abundance did not differ between *Nfe2l1^fl/fl^* (wt) mice and *Nfe2l1^fl/+^;Tg(Cela1-cre/ERT)* (*Nfe2l1*^PAC^ Het) mice (Figures S2D-E). Accordingly, all subsequent comparisons were performed between *Nfe2l1*^PAC^ Het and KO littermates, thereby controlling for tamoxifen exposure, CreERT expression, and genetic background.

Given the canonical function of NFE2L1 in regulating proteasome-subunit genes, we first asked whether NFE2L1 deficiency compromises pancreatic proteasomal activity during a postprandial challenge. We crossed *Nfe2l1*^PAC^ Het or KO mice with the *Tg(CAG-UbG76V/GFP)* proteasome reporter line (51). Despite efficient NFE2L1 depletion, Ub^G76V^-GFP levels were comparable between Het and KO pancreata 4 h after refeeding (Figures S2F-G), indicating that proteasomal activity is largely maintained in the absence of NFE2L1. To assess the long-term consequences of NFE2L1 deficiency, Het and KO mice were monitored for 16 weeks (Figure S2H). Plasma amylase levels remained comparable between genotypes (Figure S2I), and the endpoint pancreatic histology revealed no evidence of parenchymal injury, immune-cell infiltration, or fibrosis (Figure S2K). Transcriptional profiling at week 16 confirmed sustained deletion of *Nfe2l1* in the pancreas without compensatory upregulation of *Nfe2l2* (Figures S2J). The expression of proteasome-associated genes, including *Psma1* and *Psmd1*, also remained unchanged. In contrast, genes involved in GSH metabolism, including *Gclc*, *Gsta3*, and *Gsta4*, were modestly reduced by approximately 20–30% in KO pancreata (Figure S2J). Collectively, these findings indicate that NFE2L1 deficiency does not cause spontaneous pancreatic injury under basal *ad libitum* conditions, but may selectively compromise GSH homeostasis in PACs.

### NFE2L1 deficiency exacerbates caerulein-induced pancreatic injury and inflammation

Having established that NFE2L1 is activated in PACs both postprandially and upon ex vivo caerulein stimulation (Figure 1), and that its deficiency is well-tolerated under basal conditions (Figures S2H-K), we next asked whether NFE2L1 becomes functionally indispensable for PACs under pathophysiological stress. To this end, we first employed caerulein-induced acute pancreatitis (CIAP), which is widely used to induce a reproducible and self-limiting model of AP in rodents (52, 53). Caerulein was administered (7 hourly injections of 50 μg/kg daily), and cohorts of *Nfe2l1*^PAC^ Het and KO mice were sacrificed on Day 1, Day 2, or Day 3 following the first injection, in order to capture acute injury, early inflammatory, and fibroinflammatory phases of the exocrine pancreas (54), respectively (Figure 2A). Western blotting of CIAP-D1 pancreatic lysates confirmed successful induction of pancreatitis in *Nfe2l1*^PAC^ Het controls, as evidenced by reduced CPA1 (carboxypeptidase A1, a digestive enzyme that reflects acinar cell identity) abundance (55), elevated SOX9 (a ADM marker) (49), increased levels of PERK and ATF3 (ISR/ER stress markers) (21), and accumulation of HMOX1, COX2, CHAC1, 4-HNE, and MDA (oxidative stress markers) and pan-ubiquitinated proteins (Figures 2D, S3C). Notably, NFE2L1 also accumulated in control mice upon CIAP, suggesting that NFE2L1 responds not only to postprandial stimulation but also to pancreatitis-associated stress (Figures 2D, S3C). NFE2L1 protein was markedly reduced in *Nfe2l1*^PAC^ KO lysates, while NFE2L2 levels were unchanged between genotypes, confirming the absence of compensatory paralog upregulation (Figures 2D, S3C).

**Figure 2.**
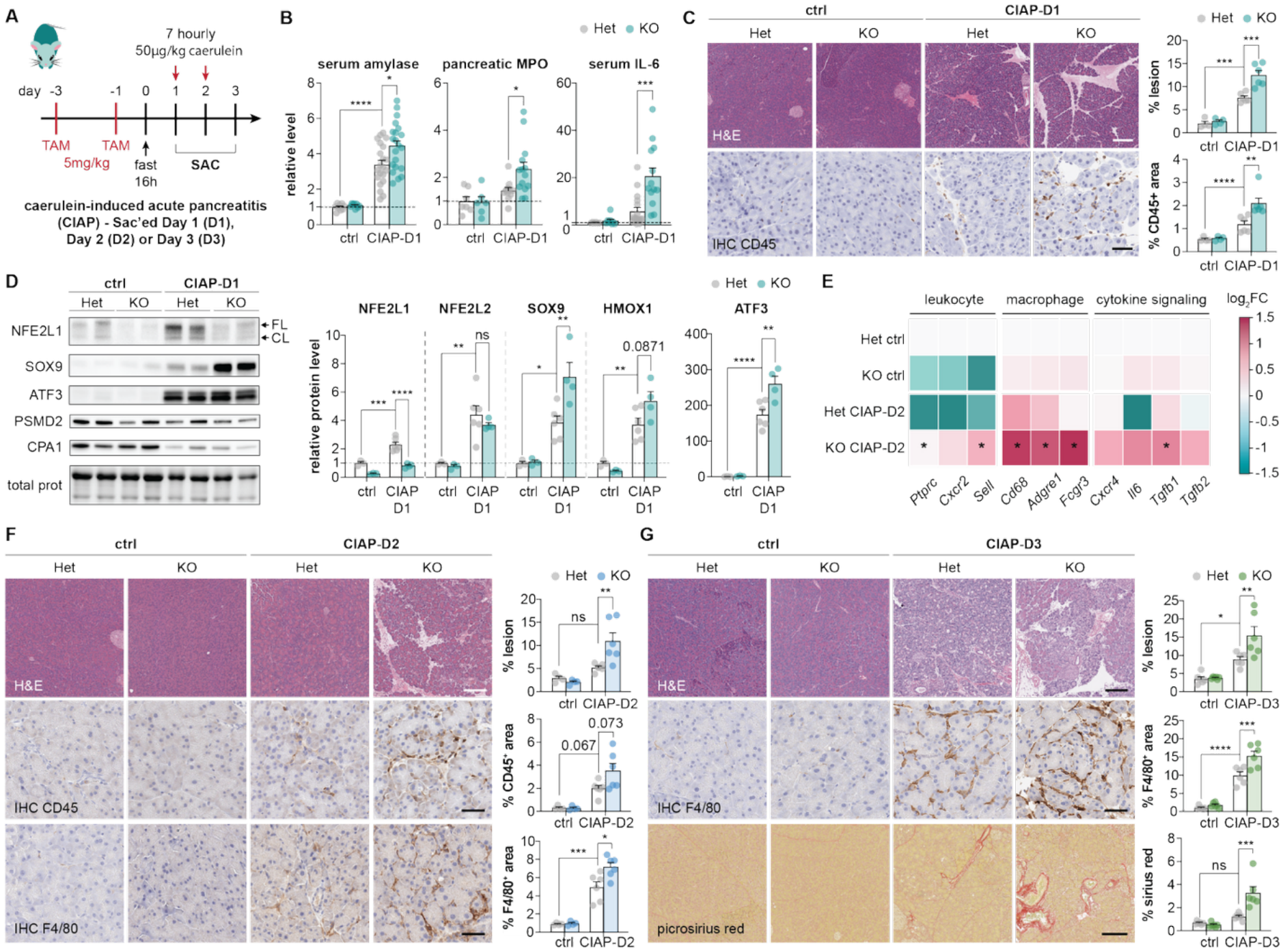
NFE2L1 deficiency exacerbates caerulein-induced pancreatic injury and inflammation. (**A**) Schematic illustration of the CIAP model. Male *Nfe2l1*^PAC^ Het or KO mice (12-14 weeks old) were fasted for 16h from 4pm on day 0 and refed for 4h prior to receiving caerulein (50μg/kg/injection). Samples were collected either 8h (day 1, D1) or 24h (day 2, D2) after the first caerulein injection. A separate cohort received caerulein (50 μg/kg) on each of two consecutive days, and samples were collected 48 h after the first injection (day 3, D3). (**B**) Serum amylase activity, pancreatic myeloperoxidase (MPO) activity, and serum interleukin IL-6 levels at D1. MPO activity was normalized to total pancreatic protein content. Data were combined from 4-5 independent cohorts and subsequently normalized to the mean value of vehicle-treated Het controls. *n* = 6-9 for control groups, *n* = 21 for CIAP groups for serum amylase measurements, *n* = 11-17 for MPO and IL-6 measurements in CIAP groups. (**C**) H&E and CD45 staining of D1-pancreatic sections from *Nfe2l1*^PAC^ Het and KO with ctrl treatment or CIAP. Scale bar, H&E, 200 µm; IHC CD45, 50 µm. Quantification of interstitial lesion area, and CD45-positive area normalized to total pancreatic area, are shown on the right. *n* = 4-6. (**D**) Immunoblot analysis of D1 pancreatic lysates from *Nfe2l1*^PAC^ Het and KO mice. Densitometric analysis of NFE2L1/2, SOX9, HMOX1, and ATF3 protein levels from the immunoblot was shown on the right. Normalized values were shown as fold change to the mean of vehicle-treated controls. *n* = 3-6. Extended blots are shown in **Fig. S3C**. (**E**) Heatmap of pancreatic transcript levels of immune-related genes for D2, determined by RT-qPCR. Transcript levels were shown as log2 fold change of group means relative to vehicle-treated Het mice. n = 3-6. Unpaired two-tailed Student’s t test between KO CIAP and Het CIAP was performed. (**F**) H&E, CD45, and F4/80 staining of D2 pancreatic sections. Scale bar, H&E, 200 µm; CD45 and F4/80, 50 µm. Quantifications were shown on the right. *n* = 4-6. (**G**) As in (**F**), but with D3 pancreatic sections stained with H&E, F4/80, or picrosirius red, followed by quantification as indicated. Scale bar, H&E and picrosirius red, 200 µm; F4/80, 50 µm. For all bar charts, two-way ANOVA with Tukey’s multiple comparisons tests were performed, unless otherwise indicated.

At the acute phase (CIAP-D1), *Nfe2l1*^PAC^ KO mice exhibited significantly more severe pancreatic injury than controls, as evidenced by elevated serum amylase activity, pancreatic myeloperoxidase (MPO) activity, and circulating IL-6 levels (Figures 2B, S3A). Pancreatic mass relative to body weight was significantly increased in KO mice at 8 and 24 hours after CIAP induction, reflecting greater interstitial edema of the exocrine pancreas (Figure S3B). H&E staining revealed more interstitial lesion area and acinar disorganization, and IHC staining of CD45 showed significantly more leukocyte infiltration in KO pancreata (Figure 2C). Protein analysis of CIAP-D1 pancreata revealed markedly increased levels of SOX9, HMOX1, and ATF3 in KO pancreata (Figures 2D, S3C). In contrast, PSMD2, proteasome 20S α+β levels, pan-ubiquitinated protein abundance, and chymotrypsin-like proteasomal activity (56), which was used to reflect NFE2L1 activity in prior cellular studies, were not significantly different between genotypes upon CIAP (Figures S3C-E), suggesting that the exacerbated injury in KO mice is not attributable to impaired proteasomal activity.

At the early inflammatory phase (CIAP-D2), transcriptional profiling revealed a broad upregulation of inflammatory gene signatures in KO pancreata, including the pan-leukocyte marker *Ptprc*, the leukocyte homing receptor *Sell*, and macrophage-associated genes (*Cd68*, *Adgre1*, and *Fcgr3*), accompanied by increased *Tgfb1* expression, whereas *Cxcr2*, *Cxcr4*, *Il6*, and *Tgfb2* followed a similar trend without reaching statistical significance (Figure 2E). Histopathological analysis at CIAP-D2 showed that, while interstitial lesion area had begun to decrease in controls relative to CIAP-D1, lesion area remained elevated and significantly greater in KO pancreata, suggesting that NFE2L1 deficiency not only exacerbates the initial injury but also impairs the resolution of pancreatic damage (Figure 2F). CD45-positive leukocyte infiltration increased from CIAP-D1 to D2 in both genotypes, but remained greater in KO pancreata, and F4/80-positive macrophage infiltration was elevated in KO compared to Het at this timepoint (Figure 2F).

By the fibroinflammatory phase (CIAP-D3), pancreatic pathology in KO mice continued to worsen. Interstitial lesion area remained significantly more expanded in KO pancreata by H&E staining (Figure 2G). Infiltration of CD45-positive leukocytes and F4/80-positive macrophages at CIAP-D3 were greater in KO than in controls, reflecting a sustained and amplified inflammatory response that failed to resolve in the absence of NFE2L1 (Figures 2G, S3H-I). Picrosirius red staining revealed significantly higher levels of collagen deposition in KO mice, indicating progression toward pancreatic fibrosis, a hallmark of chronic disease, which was absent in controls at this timepoint (Figure 2G). At the molecular level, no obvious compensatory response from NFE2L2 protein was evident in KO pancreata at CIAP-D3, while F4/80 and ATF3 protein levels were markedly elevated, consistent with sustained macrophage infiltration and unresolved ISR activation, respectively (Figures S3F-G). The residual NFE2L1 signal detected in some *Nfe2l1*^PAC^ KO samples at CIAP-D3 (Figure S3F) likely derives from non-acinar cells, particularly the abundant infiltrating leukocytes and macrophages.

Finally, ex vivo cultured primary *Nfe2l1* KO PACs secreted significantly higher levels of IL-6, TNF-α, and MCP-1 from 6 hours onward upon caerulein treatment, maintaining a more elevated and sustained inflammatory response throughout the 24-hour time course compared to controls (Figure S3J). Consistent with this amplified cytokine response, phosphorylation of ERK1/2 and NFκB, which are key mediators of inflammatory signal transduction in pancreatitis, was elevated in KO PACs at both 8 and 12 hours after caerulein stimulation (Figure S3K). Collectively, these findings demonstrate that NFE2L1 is activated in PACs during CIAP and plays an essential protective role in limiting pancreatic injury, oxidative stress, ADM, and the ensuing inflammatory cascade.

### Conditional overexpression of NFE2L1 protects PACs against caerulein-induced acute pancreatitis

We next asked whether potentiating NFE2L1 activity in PACs confers additional protection against pancreatitis insults in vivo. The aforementioned *Nfe2l1* Tg gain-of-function model was used and subjected to the same CIAP protocol with samples harvested on Day 1 and Day 3 (Figures S2A, S4A). At CIAP-D1, *Nfe2l1*^PAC^ Tg mice exhibited attenuated pancreatic injury compared to wild-type controls. Pancreatic mass relative to body weight was significantly lower in Tg mice, and pancreatic levels of TNF-α and IL-6 were reduced in the Tg pancreata (Figure S4B-C). Histopathological staining revealed significantly less parenchymal lesion area, and less infiltration of leukocytes in Tg pancreata as compared to controls (Figures S4E-H). Protein analysis demonstrated that NFE2L1 overexpression was associated with increased levels of trypsinogen, and reduced levels of SOX9, ATF3, CHAC1, MDA-, and 4-HNE-adducts, indicating better preservation of acinar cell identity and attenuation of pancreatic ADM induction, ISR activation, and oxidative stress (Figure S4D). The protective effects of NFE2L1 reconstitution were further sustained and even more pronounced at the fibroinflammatory phase (CIAP-D3). Consistent with CIAP-D1, Tg pancreata exhibited significantly less lesion by H&E staining (Figures S4I-J). IHC staining also revealed fewer SOX9-positive cells, reduced CD45-positive leukocyte, and F4/80-positive macrophage infiltration in Tg pancreata at CIAP-D3 as compared to controls (Figures S4K-P). At the molecular level, SOX9 and F4/80 levels were reduced in Tg pancreata, corroborating the attenuation of ADM and macrophage-driven inflammation by transgenic NFE2L1 (Figures S4Q-R). Phosphorylation of ribosomal protein S6 was significantly better preserved in *Nfe2l1*^PAC^ Tg pancreata at CIAP-D3 (Figure S4Q-R), suggesting that transgenic NFE2L1 maintains anabolic capacity in PACs despite ongoing pancreatitis insults. Collectively, these findings demonstrate that augmenting NFE2L1 activity in PACs confers protection against CIAP.

### NFE2L1 protects PACs against alcohol/palmitoleic acid-induced acute pancreatitis

We also investigated NFE2L1 function in another AP model, induced by combined intraperitoneal administration of ethanol and its non-oxidative metabolite palmitoleic acid (POA), which recapitulate key pathological features of alcohol-induced pancreatitis (AIAP) in humans (57, 58). *Nfe2l1*^PAC^ Het and KO mice, as well as wild-type and *Nfe2l1*^PAC^ Tg mice, were subjected to two hourly injections of POA (100 μg/kg) and ethanol (0.8 g/kg) and sacrificed on day 2 (Figures S5A, S5I). Upon AIAP induction, H&E staining revealed greater lesion area in KO pancreata (Figures S5B-C), accompanied by significantly more CD45-positive leukocyte infiltration (Figures S5D-E) and an increase in SOX9-positive cells, indicating heightened ADM induction (Figures S5F-G). Eosin intensity, indicative of zymogen granule content and the secretory identity of PACs, was significantly reduced in KO pancreata upon AIAP (Figure S5H). Conversely, Tg mice were markedly protected against AIAP. Interstitial lesion area was significantly reduced in Tg pancreata compared to controls (Figures S5J-K), and leukocyte infiltration was attenuated (Figures S5L-M). SOX9-positive cell density was significantly lower, confirming suppression of ADM by transgenic NFE2L1 overexpression (Figures S5N-O), and eosin intensity was significantly better preserved in Tg pancreata (Figure S5P). These findings collectively extend the protective role of NFE2L1 in PACs to an etiologically distinct model of AP, reinforcing its role as a relevant guardian of the exocrine pancreas integrity against broad array of pathophysiological insults.

### NFE2L1 regulates glutathione synthesis in PACs

Having established a protective role for NFE2L1 in PACs using these loss- and gain-of-function studies, we next sought to investigate the underlying molecular mechanisms. To identify *bona fide* downstream targets of NFE2L1 in PACs, we performed transcriptomic analysis on ex vivo cultured primary wild-type and *Nfe2l1*^PAC^ KO PACs transduced with adenoviruses expressing LacZ, NFE2L1-FL, or NFE2L1-CL. The direct comparison of wild-type, NFE2L1-deficient PACs, and those reconstituted with specific NFE2L1 isoforms enabled unambiguous identification of NFE2L1-dependent transcriptional programs (Figure 3A). Principal component analysis (PCA) revealed that the four groups (wild-type + LacZ, *Nfe2l1*^PAC^ KO + LacZ, KO + NFE2L1-FL, and KO + NFE2L1-CL) formed distinct transcriptional clusters (Figure S6A). Overall, each condition retains a modest number of uniquely expressed genes (159–237), validating the transcriptional comparability between groups (Figure S6B). NFE2L1-dependent genes were thus defined as those significantly altered in KO PACs relative to wild-type controls and restored by NFE2L1-CL reconstitution, yielding 169 downregulated and 248 upregulated genes (Figures 3B, S6C; see Methods).

**Figure 3.**
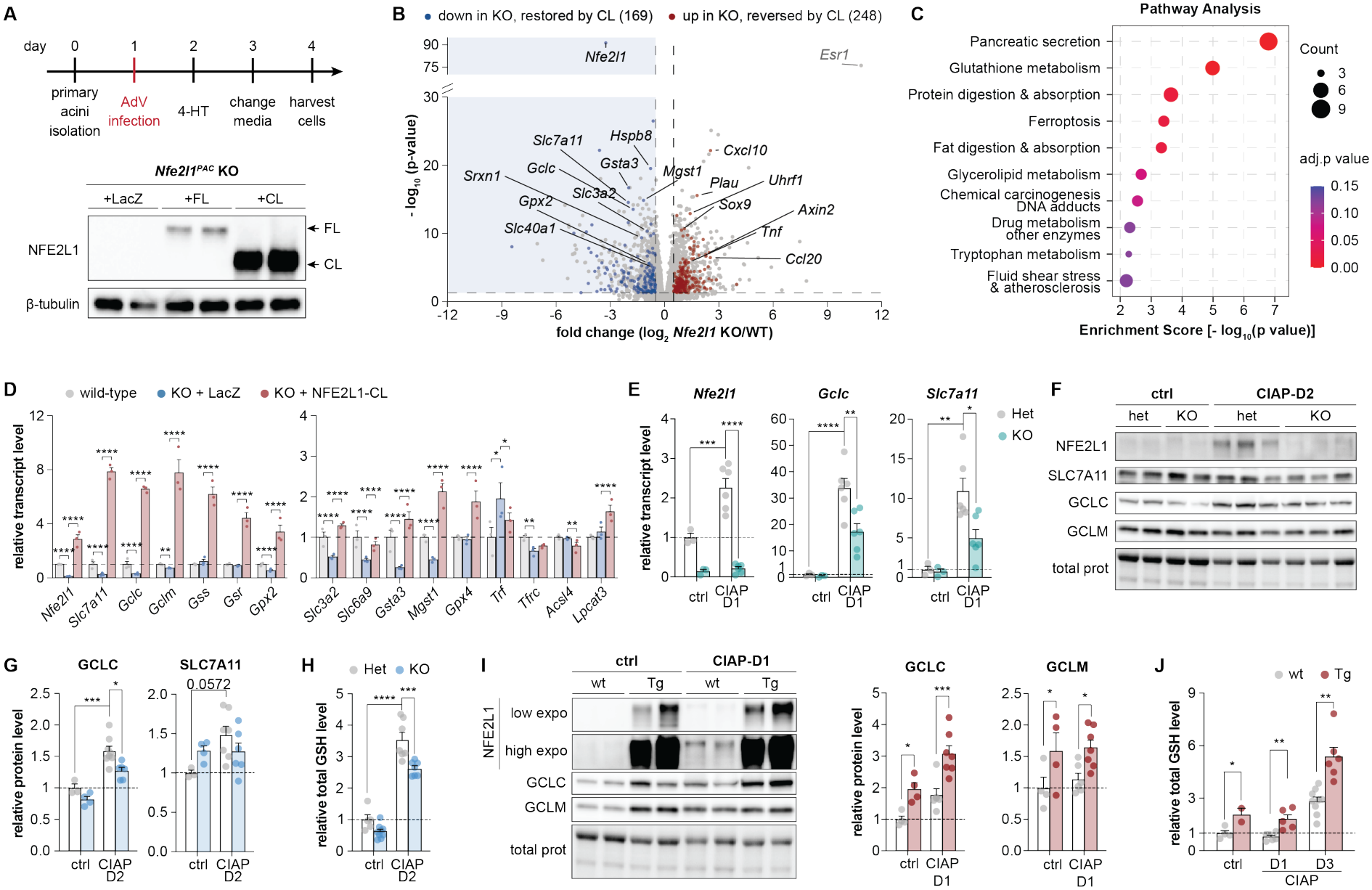
NFE2L1 regulates glutathione synthesis in PACs. (**A**) Experimental workflow for transcriptomic profiling of primary PACs isolated from *Nfe2l1^fl/fl^* and *Nfe2l1^fl/fl^;Tg(Cela1-cre/ERT)* mice. Cells were transduced with adenoviruses (AdVs) expressing LacZ, NFE2L1-FL, or NFE2L1-CL. Immunoblots confirming AdV-mediated NFE2L1 re-expression in *Nfe2l1* KO cells were shown at the bottom. (**B**) Volcano plot of differentially expressed genes. Genes downregulated or upregulated in KO cells and subsequently rescued by NFE2L1-CL re-expression are highlighted blue or red, respectively. Vertical dashed lines indicate log_2_ fold change cutoffs of ±0.5, and the horizontal dashed line indicates a *p*-value threshold of 0.05. (**C**) KEGG pathway enrichment analysis (Enrichr, KEGG 2026) of genes downregulated in *Nfe2l1*^PAC^ KO PACs and restored by NFE2L1-CL (*n* = 169). The ten pathways with the lowest *p*-values are shown. Dot size represents gene count, and color indicates Benjamini-Hochberg-adjusted *p*-value. (**D**) Gene expression analysis of a subset of glutathione and ferroptosis-related genes in primary PACs. DESeq2-normalized read counts were shown as fold change to the mean of wild-type controls. *n* = 3. DESeq2 Wald test with Benjamini–Hochberg correction was performed. (**E**) Gene expression analysis in D1-pancreatic lysates from *Nfe2l1*^PAC^ Het or KO mice with ctrl treatment or CIAP, collected as in Fig. 2**(B-D)**. Expression levels were shown as fold change to the mean of *Nfe2l1*^PAC^ Het controls. *n* = 3 for control groups, *n* = 6 for CIAP groups. (**F**) Immunoblot analysis in D2-pancreatic lysates from *Nfe2l1*^PAC^ Het or KO mice with ctrl treatment or CIAP, collected as in Fig. 2(**E-F**). (**G**) Densitometry of GCLC and SLC7A11 protein levels in (**F**). Normalized values were shown as fold change to the mean of *Nfe2l1*^PAC^ Het controls. *n* = 3-4 for control groups, *n* = 6-7 for CIAP groups. (**H**) Quantification of total glutathione (GSH) levels in D2-pancreatic lysates from *Nfe2l1*^PAC^ Het or KO mice with ctrl treatment or CIAP, collected as in (**F**). Normalized values were shown as fold change to the mean value of Het controls. *n* = 5-9. (**I**) As in (**F**), but with immunoblot analysis of D1-pancreatic lysates from wt or *Nfe2l1^fl/fl^;Rosa26(TRE-floxed STOP-Nfe2l1);Tg(Cela1-cre/ERT)* (*Nfe2l1*^PAC^ Tg) mice, collected as in **Fig. S4**(**B-H**), with densitometry shown on the left. Normalized values were shown as fold change to the mean of wild-type controls. *n* = 4-7. (**J**) As in (**H**), but with quantification of total GSH levels in D1 and D3-pancreatic lysates from wt and *Nfe2l1*^PAC^ Tg mice with ctrl treatment or CIAP, collected as in **Fig. S4**. Normalized values were shown as fold change to the mean of wild-type controls. *n* = 2-9. Multiple unpaired t tests with Holm-Šídák correction were performed. For all bar charts, two-way ANOVA with Tukey’s multiple comparisons tests were performed, unless otherwise indicated.

KEGG pathway enrichment analysis of NFE2L1-dependent downregulated genes identified GSH metabolism and ferroptosis among the most significantly enriched pathways, alongside pancreatic secretion, and protein and fat digestion and absorption, which comprised digestive enzyme transcripts characteristic of differentiated PACs (Figure 3C). Downregulated genes in KO include those encoding amino acid transporters (*Slc7a11*, *Slc3a2*) that supply substrates for GSH synthesis, the catalytic subunit of the rate-limiting GSH synthesis enzyme (*Gclc*), and GSH-utilizing enzymes (*Gsta2*, *Gsta3*, *Mgst1, Gpx2*) (Figures 3B, S6C). Conversely, genes upregulated in KO PACs and suppressed by NFE2L1-CL included inflammatory mediators (*Cxcl10*, *Ccl20*, *Tnf*), the ADM regulator *Sox9*, and cell cycle genes (*Ccne1*, *Uhrf1*) (Figures 3B, S6C). Analysis of individual ferroptosis-related genes showed that transcripts involved in GSH synthesis (*Slc3a2*, *Slc6a9*, *Slc7a11*, *Gclc*, *Gclm*) and utilization (*Gsta3*, *Mgst1*, *Gpx2*) were downregulated in KO PACs and, together with *Gss* and *Gsr*, robustly induced by NFE2L1-CL reconstitution (Figure 3D). In contrast, genes encoding the canonical ferroptosis suppressor GPX4, iron transport and uptake regulators (*Trf*, *Tfrc*), and pro-ferroptotic polyunsaturated fatty acid (PUFA)-phospholipid remodelling enzymes (*Acsl4*, *Lpcat3*) (26) were unaltered or only modestly altered upon loss of NFE2L1 (Figure 3D), indicating that endogenous NFE2L1 primarily controls the supply of GSH for peroxide detoxification rather than the machinery that executes ferroptosis.

To determine the in vivo relevance of these transcriptional findings, we examined GSH pathway gene and protein expression in pancreatic lysates from *Nfe2l1*^PAC^ Het and KO mice challenged by CIAP. At CIAP-D1, *Gclc* and *Slc7a11* transcript levels were significantly reduced in KO pancreata compared to controls (Figure 3E). At the protein level, GCLC was significantly reduced, whereas SLC7A11 and GCLM were moderately affected, in KO pancreata at CIAP-D2 (Figures 3F-G), and total GSH content was markedly depleted in KO pancreata (Figure 3H), demonstrating that NFE2L1 deficiency impairs GSH synthesis in vivo during pancreatitis. Conversely, *Nfe2l1*^PAC^ Tg pancreata exhibited significantly elevated GCLC and GCLM protein levels at CIAP-D1 (Figure 3I), and total GSH content was significantly increased in Tg pancreata at both CIAP-D1 and CIAP-D3 compared to controls (Figure 3J), further corroborating that NFE2L1 is required for maintaining GSH biosynthetic capacity in PACs under pathophysiological conditions. The NFE2L1-dependent regulation of GCLC and GSH was further confirmed in the AIAP model, where GCLC protein was elevated in *Nfe2l1*^PAC^ Tg pancreata as compared to controls (Figures S6D-E). Moreover, total GSH content was reduced in KO but elevated in Tg pancreata compared to their respective controls upon AIAP (Figures S6F). Together, these findings establish NFE2L1 as a transcriptional driver of GSH synthesis in PACs, and demonstrate that this regulatory axis is functionally engaged across distinct experimental models of pancreatitis.

### Lipid peroxidation activates NFE2L1 independently of proteasomal inhibition

The canonical mechanism of NFE2L1 activation involves inhibition of proteasomal activity, which triggers a bounce-back transcriptional response to restore proteasome capacity (34, 35). However, our observation that NFE2L1-CL accumulates in postprandial PACs without evident proteasomal inhibition (Figures S1D-E) prompted us to investigate the presence of an alternative, proteasome-independent activation mechanism in PACs. Given that refeeding induces lipid peroxidation in the pancreas, as evidenced by induction of ferroptotic stress markers (*Chac1*, *Hmox1*, *Tfrc*) at the transcriptional level (Figure S1A) and elevated 4-HNE adducts (Figure 4A), we hypothesized that lipid peroxidation may serve as an upstream signal for NFE2L1 activation.

**Figure 4.**
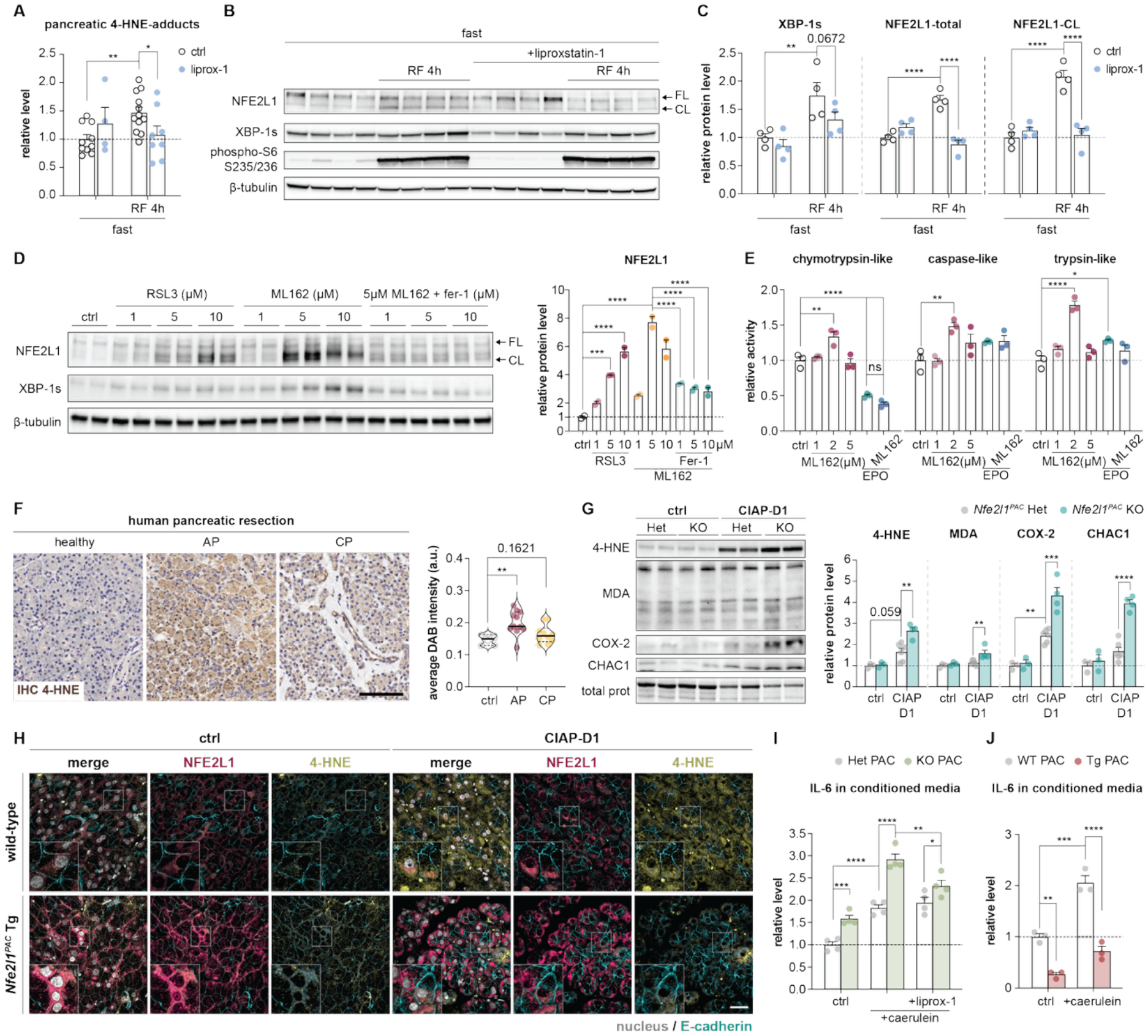
NFE2L1 attenuates stress-induced lipid peroxidation in PACs. (**A**) Quantification of pancreatic 4-hydroxynonenal (HNE) protein adduct levels by ELISA from fasted or RF mice treated with vehicle ctrl or liproxstatin-1 (liprox-1). Normalized values were shown as fold change to the mean of fasted controls. Data were combined from three independent cohorts. Fasted ctrl, n = 10; RF ctrl, n = 12; fasted liprox-1, n = 4; RF liprox-1, n = 8. (**B**) As in (**A**), but with immunoblot analysis. (**C**) Densitometry of protein levels in (**B**). Normalized values were shown as fold change to the mean of fasted controls. *n* = 4. (**D**) Immunoblot analysis in 266-6 PACs treated for 3 hours with increasing doses of RSL3 or ML162, or with 5 µM ML162 combined with increasing doses of ferrostatin-1 (Fer-1). All cells were switched to 1 g/L glucose DMEM full media 24 hours prior to drug treatment. Densitometry was shown on the right. Normalized values were shown as fold change to the mean of vehicle controls. *n* = 2. (**E**) Proteasomal chymotrypsin-like, caspase-like, and trypsin-like activities in 266-6 PACs treated for 3 hours with ML162 or ML162 combined with 20 nM epoxomicin (EPO), a proteasome inhibitor. Enzymatic kinetics were monitored for 15 minutes and the slopes were used to reflect proteasomal activity. Values were normalized to the mean of vehicle controls. *n* = 3. (**F**) IHC staining for 4-HNE adducts in pancreatic resection specimens from healthy controls, AP, and CP human patients. Scale bar, 100 µm. Quantification of average DAB intensity was shown on the right. *n* = 6-11. *p*-values are indicated (unpaired two-tailed Welch’s t-test). Medians ± interquartile range are shown. (**G**) Immunoblot analysis in D1-pancreatic lysates from *Nfe2l1*^PAC^ Het or KO mice with ctrl treatment or CIAP, collected as in Fig. 2(**B-D**). Normalized densitometries were shown as fold change to the mean of *Nfe2l1*^PAC^ Het controls. Extended blots are shown in **Fig.S3**(**C**). *n* = 3-6. (**H**) Immunofluorescence staining of pancreatic sections from WT or *Nfe2l1*^PAC^ Tg mice with ctrl treatment or CIAP at D1, collected as in **Fig. S4**(**B-H**). Sections were stained with rabbit anti-NFE2L1 and Alexa Fluor 647-conjugated secondary antibodies (magenta), and Alexa Fluor 568-conjugated mouse anti-4-HNE (yellow). Alexa Fluor 488-conjugated rat anti-E-cadherin was used to delineate cell boundaries (cyan) and nuclei were stained with DAPI (grey). Boxed regions were magnified x2.5 and shown in the inset. Scale bar, 20 µm. (**I**) Quantification of IL-6 levels in conditioned media from *Nfe2l1*^PAC^ Het or KO primary PACs treated with vehicle control or 1 µM caerulein, with or without 10 µM liproxstatin-1. Normalized values were shown as fold change to the mean of *Nfe2l1*^PAC^ Het controls. *n* = 4 from two mice per genotype. (**J**) As in (**I**), but with IL-6 levels in conditioned medium from WT or *Nfe2l1*^PAC^ Tg primary PACs. Normalized values were shown as fold change to the mean of WT controls. *n* = 3. For all bar charts, two-way ANOVA with Tukey’s multiple comparisons tests were performed, unless otherwise indicated.

To test this hypothesis in vivo, mice were administered liproxstatin-1 (59), a radical-trapping antioxidant that suppresses lipid peroxidation. Liproxstatin-1 pre-treatment significantly reduced pancreatic 4-HNE adduct levels upon refeeding (Figure 4A), and markedly suppressed the accumulation of NFE2L1-CL and total NFE2L1 upon refeeding, without affecting phosphorylation of ribosomal protein S6 (Figures 4B-C), demonstrating that lipid peroxidation primes postprandial NFE2L1 activation in vivo independent of the anabolic activation of protein synthesis. XBP-1s levels were also reduced by liproxstatin-1 treatment (Figures 4B-C), suggesting that lipid peroxidation contributes, at least in part, to ER stress and UPR activation in postprandial PACs.

To further dissect the lipid peroxidation-NFE2L1 axis in vitro, we treated 266-6 PACs with a panel of ferroptosis inducers, at doses and time frames that increase lipid peroxidation without causing cell death. These were conducted in low-glucose medium (1 g/L) to approximate physiological glucose concentrations and reduce glucose-derived oxidative stress (60), which may compromise the response window of ferroptosis inducer-driven NFE2L1 activation. Acute treatment (3-hour) with GPX4 inhibitor RSL3 or ML162 (61–63) promoted dose-dependent accumulation of NFE2L1-CL, whereas system Xc^-^ inhibitors erastin and erastin-2 (64–66), as well as the GPX4-degrading and CoQ10-depleting ferroptosis inducer FIN56 (67), failed to significantly activate NFE2L1 (Figures S7A-B). These findings support that NFE2L1 activation is preferentially triggered by GPX4 inhibition-associated lipid peroxidation rather than by GSH depletion alone or alternative ferroptotic mechanisms. Consistently, co-treatment with ferrostatin-1 (65), a lipid peroxidation inhibitor, suppressed ML162-induced accumulation of NFE2L1-CL (Figure 4D), confirming that lipid peroxidation serves as the proximal signal driving NFE2L1 activation.

Since postprandial NFE2L1 activation coincides with elevated lipid peroxidation in the pancreas, we next asked which fatty acid (FA) species are capable of activating NFE2L1. Treatment of 266-6 cells with a panel of FAs spanning saturated (16:0, 18:0), monounsaturated (18:1n9), cyclopropanated (C19Δ), and polyunsaturated species (18:2n6, 18:3n3, 18:3n6, 20:3n6, 20:4n6) revealed that only arachidonic acid (20:4n6) significantly activated NFE2L1, but not other FAs (Figures S7C-D), indicating the requirement for highly oxidizable polyunsaturated FA chains as the proximal lipid peroxidation signal for NFE2L1 activation.

Importantly, ML162-induced acute NFE2L1 activation was not accompanied by inhibition of proteasomal activity. While epoxomicin (EPO), a proteasome inhibitor and canonical NFE2L1 activator (31, 68), markedly reduced chymotrypsin-like proteasomal activity, ML162 treatment did not inhibit but instead significantly increased chymotrypsin-, caspase- and trypsin-like proteasomal activities (Figures 4E, S7E-F), likely reflecting enhanced NFE2L1-dependent proteasome biogenesis. Furthermore, co-treatment with ML162 and EPO exerted additive effects on NFE2L1-CL accumulation, without further suppressing the EPO-inhibited chymotrypsin-like proteasomal activity (Figures 4E, S7G-H), suggesting that lipid peroxidation and proteasomal inhibition activate NFE2L1 through parallel mechanisms.

### NFE2L1 attenuates ferroptotic stress in PACs during pancreatitis

Having established that lipid peroxidation activates NFE2L1 in PACs, we next asked whether NFE2L1 in turn suppresses lipid peroxidation and the associated ferroptotic stress during pancreatitis. To first establish the clinical relevance of lipid peroxidation in human pancreatitis, we performed IHC staining for 4-HNE on pancreatic resection specimens from healthy individuals and patients with AP or CP. 4-HNE staining was significantly elevated in AP pancreata compared to controls, with a trend toward elevation in CP (Figure 4F), demonstrating that ferroptotic stress is a feature of human pancreatitis. In experimental CIAP model, ferroptotic stress markers were significantly elevated in *Nfe2l1*^PAC^ KO pancreata compared to controls at the acute injury phase (CIAP-D1). Protein levels of 4-HNE-, MDA-adducts, COX-2, and CHAC1 (69) were all markedly increased in KO pancreata (Figure 4G), indicating that NFE2L1 deficiency results in heightened and unresolved lipid peroxidation during pancreatitis. Conversely, immunofluorescence co-staining of NFE2L1 and 4-HNE in pancreatic sections showed that *Nfe2l1*^PAC^ Tg PACs exhibited reduced 4-HNE signal compared to controls upon caerulein challenge (Figure 4H), confirming that transgenic NFE2L1 overexpression attenuates lipid peroxidation in PACs during pancreatitis.

To extend in vitro findings from Figure 4D to a more physiologically relevant context, we treated primary PACs with caerulein in the presence or absence of liproxstatin-1. Caerulein promoted NFE2L1-CL accumulation in control PACs, concomitantly with increased levels of SOX9 and ATF3 (Figures S7I-J). Moreover, KO PACs exhibited greater SOX9 and ATF3 levels relative to controls upon caerulein challenge (Figures S7I-J), confirming that the exacerbated stress responses observed in vivo upon CIAP are cell-autonomous. Interestingly, liproxstatin-1 suppressed NFE2L1-CL accumulation in caerulein-stimulated Het PACs, and concurrently reduced SOX9 levels in Het PACs while ATF3 remained elevated (Figures S7I-J). These findings demonstrate that lipid peroxidation contributes to NFE2L1 activation in PACs under pathophysiological secretagogue stimulation, whereas persistent ATF3 induction in NFE2L1-deficient PACs likely reflects that ISR activation occurs independently of lipid peroxidation. We next asked whether ferroptotic stress contributes to the heightened inflammatory tone observed in NFE2L1-deficient PACs (Figure S3J). Caerulein treatment significantly increased IL-6 secretion in both Het and KO PACs, with KO PACs secreting substantially higher levels of IL-6 than controls (Figure 4I), consistent with their exaggerated inflammatory phenotype in vivo (Figure 2). Importantly, co-treatment with liproxstatin-1 significantly reduced IL-6 secretion from caerulein-stimulated KO PACs (Figure 4I), indicating that ferroptotic stress contributes to the heightened inflammatory response associated with NFE2L1 deficiency.

Conversely, *Nfe2l1*^PAC^ Tg PACs secreted significantly less IL-6 than control PACs following caerulein stimulation (Figure 4J), further confirming that NFE2L1 activity suppresses the ferroptosis-driven inflammatory response in PACs. Consistently with our in vivo CIAP data (Figures 4G-H, S4), NFE2L1 overexpression reduced 4-HNE adducts, SOX9, and ATF3 in caerulein-treated primary PACs while increasing GCLC and GCLM abundance (Figure S7K). However, in the absence of DDI2, transgenic NFE2L1 was retained predominantly in its full-length form and failed to generate NFE2L1-CL (Figure S7K). Under these conditions, GCLC and GCLM protein levels were reduced, whereas 4-HNE adducts, SOX9, and ATF3 levels were restored to levels comparable to those observed in control PACs (Figure S7K), demonstrating that the protective effects of NFE2L1 overexpression require DDI2-dependent proteolytic activation to enable downstream transcriptional activity. Collectively, these findings demonstrate that activated NFE2L1 suppresses ferroptotic stress and the associated inflammatory response during pancreatitis.

### NFE2L1 selectively protects PACs against ferroptosis through glutathione synthesis

Having established that NFE2L1 suppresses lipid peroxidation in PACs during pancreatitis through a GCLC-dependent mechanism, we next sought to directly determine whether NFE2L1 protects PACs specifically against ferroptosis, and whether this protection is mechanistically dependent on GCLC-mediated GSH synthesis. We first tested primary PACs isolated from *Nfe2l1*^PAC^ Het and KO mice. KO primary PACs were significantly more sensitive to RSL3-induced ferroptosis compared to controls, with viability reduced to approximately 15% at a dose that left control PACs at approximately 65%, which was rescued by liproxstatin-1, a specific anti-ferroptosis drug (Figure 5A). In 266-6 cells, siRNA-mediated *Nfe2l1* knockdown shifted the RSL3 dose-response curve leftward, as compared to non-targeting controls (Figure 5E). The heightened ferroptosis susceptibility of si*Nfe2l1*-treated cells was rescued by liproxstatin-1 or the cell-permeable GSH ethyl ester (GSHee) (70), directly implicating GSH depletion as the mechanism of sensitization (Figure 5E). In contrast, neither the necrosis inhibitor necrostatin-1 nor the apoptosis inhibitor Z-VAD-FMK rescued si*Nfe2l1*-treated cells from RSL3-induced cell death (Figure 5E). qPCR analysis confirmed efficient *Nfe2l1* knockdown without compensatory upregulation of *Nfe2l2*, and demonstrated that si*Nfe2l1*-treated cells exhibited significantly reduced *Gclc* and *Slc7a11* expression both at baseline and RSL3-treated condition, with further induction of ER stress marker, *Atf3*, and ferroptotic stress markers (*Chac1*, *Ptgs2/Cox-2*) upon RSL3 treatment, while a proteasome subunit gene, *Psmd1*, remained unchanged (Figure S8A). Furthermore, *Nfe2l1* knockdown did not significantly alter IC50 for rotenone, staurosporine, or hydrogen peroxide, inducers of mitochondria-dependent apoptosis, kinase-dependent apoptosis, or oxidative necrosis, respectively (Figure 5F).

**Figure 5.**
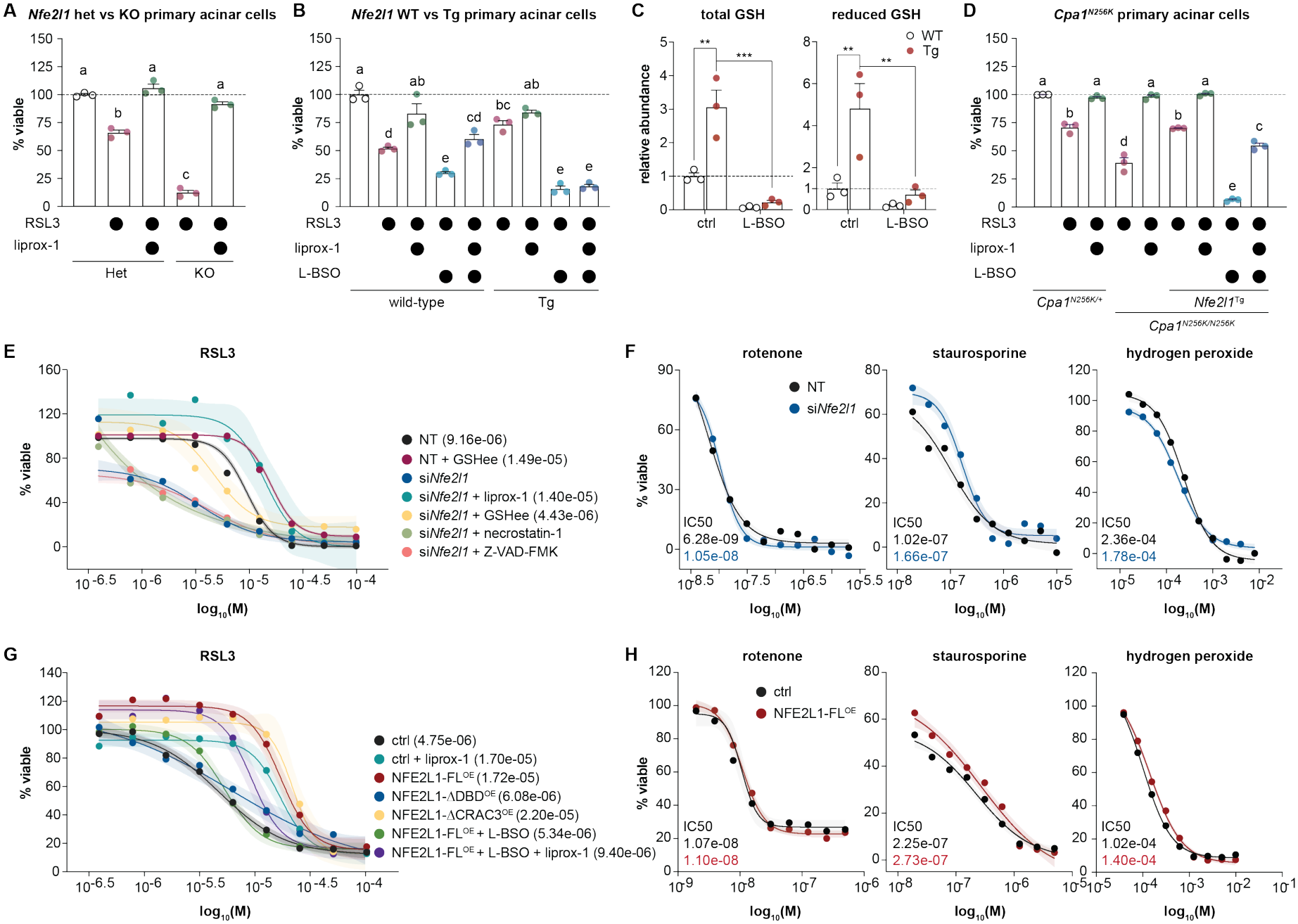
The NFE2L1-GCLC axis protects against ferroptosis in PACs. (**A**) Cell viability of *Nfe2l1*^PAC^ Het or KO primary PACs upon 16h-treatment with vehicle control or RSL3 (4 µM) ± liproxstatin-1 (5 µM). Viability was normalized as a percentage of untreated controls within each genotype group. Equal numbers of cells were used as the input. *n* = 3. Groups sharing the same letter are not significantly different (*p* > 0.05, one-way ANOVA with Tukey’s multiple comparisons test). (**B**) As in (**A**), but with cell viability of wild-type or *Nfe2l1*^PAC^ Tg PACs upon 16h-treatment with vehicle or RSL3 (2 µM) ± liproxstatin-1 (5 µM) ± 24h-pretreatment of L-BSO (a glutamate-cysteine ligase inhibitor, 1 mM). *n* = 3. (**C**) Quantification of total and reduced GSH levels by LC-MS in wild-type or *Nfe2l1*^PAC^ Tg PACs upon 24h-treatment with vehicle or L-BSO (1 mM). Reduced GSH was derivatized with N-ethylmaleimide (NEM) prior to MS analysis. Raw values were first normalized to total ion counts and subsequently to the mean value of wild-type controls. *n* = 3. Two-way ANOVA with Tukey’s multiple comparisons test was performed. (**D**) As in (**B**), but with cell viability of *Cpa1^N256K/+^* or *Cpa1^N256K/N256K^* with or without *Nfe2l1* Tg overexpression upon 16h-treatment with vehicle or RSL3 (4 µM) ± liproxstatin-1 (5 µM) ± 24h-pretreatment with L-BSO (1 mM). *n* = 3. (**E**) Dose-response curves of cell viability in 266-6 PACs transfected with non-targeting (NT) or si*Nfe2l1* siRNAs and treated for 6 hours with gradient concentrations of RSL3. Cells were co-treated with liproxstatin-1 (5 µM), necrostatin-1 (10 µM), Z-VAD-FMK (20 µM) or pre-treated for 16 hours with GSH ethyl ester (GSHee, 5 mM), as indicated. Viability was assessed as in (**A**). IC50 values derived from four-parameter logistic curve fits were shown in parentheses, and reported only for curves that attained an upper plateau within the concentration range tested. Dots represent means and shaded regions represent 95% confidence intervals. *n* = 3. (**F**) As in (**E**), but with dose-response curves of cell viability in 266-6 cells treated for 6 hours with rotenone, staurosporine, or hydrogen peroxide. *n* = 3. (**G**) As in (**E**), but with dose-response curves in control 266-6 cells and cells overexpressing different NFE2L1 variants. Cells were co-treated with liproxstatin-1 (5 µM) or pre-treated for 24 hours with L-BSO (1 mM), as indicated. *n* = 3. (**H**) As in (**F**), but with dose-response curves comparing control cells and cells overexpressing FL NFE2L1. *n* = 3.

Conversely, *Nfe2l1*^PAC^ Tg primary PACs exhibited significantly greater resistance to RSL3-induced ferroptosis compared to controls (Figure 5B). This protection was fully abrogated by L-BSO (71), a GCLC inhibitor that depletes GSH (Figure 5B), demonstrating that GCLC-mediated GSH synthesis is the critical downstream effector of transgenic NFE2L1-mediated ferroptosis protection. LC-MS analysis confirmed that Tg PACs contained significantly more total and reduced GSH levels, and that L-BSO treatment was effective in depleting GSH levels in both wild-type and Tg PACs (Figure 5C). In 266-6 cells, overexpression of NFE2L1-FL conferred robust protection against RSL3, shifting the IC50 rightward (1.72e-05) by approximately 3.6-fold compared to controls (4.75e-06) (Figure 5G). To dissect the protein domain requirements for this protection, we tested NFE2L1 mutants lacking either the DNA-binding domain (NFE2L1-ΔDBD^OE^) or the CRAC3 cholesterol-sensing domain (NFE2L1-ΔCRAC3^OE^) (27). NFE2L1-ΔDBD^OE^ failed to protect against RSL3-induced ferroptosis, with an IC50 comparable to control cells (6.08e-06), whereas NFE2L1-ΔCRAC3^OE^ retained full protection (2.20e-05) (Figure 5G), demonstrating that transcriptional activity, but not cholesterol sensing, is required for NFE2L1-mediated ferroptosis protection. Consistently, NFE2L1-FL^OE^ and NFE2L1-ΔCRAC3^OE^, but not NFE2L1-ΔDBD^OE^, significantly induced *Gclc*, *Slc7a11*, and *Psmd1* expression at basal levels, and suppressed ER stress and ferroptotic stress markers (*Atf3*, *Chac1*, *Ptgs2/Cox-2*) upon RSL3 treatment (Figure S8B). As in primary Tg PACs, L-BSO abrogated NFE2L1-FL^OE^ protection in 266-6 cells (IC50 5.34e-06), but was partially restored by the addition of liproxstatin-1 (IC50 9.40e-06) (Figure 5G), further corroborating that GSH synthesis is the primary mechanism of NFE2L1-mediated ferroptosis protection. Consistent with the specificity observed in loss-of-function experiments, NFE2L1-FL^OE^ did not significantly alter sensitivity to rotenone, staurosporine, or hydrogen peroxide (Figure 5H), further confirming the specificity of NFE2L1-mediated ferroptosis protection.

To assess the relevance of the NFE2L1-GCLC-GSH axis in a human disease-relevant context, we isolated primary PACs from *Cpa1^N256K/N256K^* mice, which is a preclinical model of human hereditary chronic pancreatitis (72), and compared their ferroptosis sensitivity to heterozygous *Cpa1^N256K/+^* controls. *Cpa1^N256K/N256K^* PACs exhibited significantly greater sensitivity to RSL3-induced ferroptosis, consistent with the chronically stressed state of these cells (Figure 5D). Transgenic NFE2L1 reconstitution in *Cpa1^N256K/N256K^* PACs significantly rescued RSL3-induced cell death, and this rescue was abrogated by L-BSO (Figure 5D), demonstrating that the NFE2L1-GCLC axis is functionally operative and therapeutically relevant in PACs carrying a human pancreatitis-causing mutation.

### NFE2L1 level and activity are reduced in human pancreatitis

To assess the translational relevance of our findings, we examined NFE2L1 expression and activity in pancreatic resection specimens from patients with AP or CP and healthy controls. Immunofluorescence staining revealed that NFE2L1 levels was significantly lower in both AP and CP pancreata compared to controls (Figure 6A). To assess whether the transcriptional activity of NFE2L1 is correspondingly diminished, IHC was performed on PSMD2, which is a proteasomal subunit gene that serves as a canonical readout of NFE2L1 transcriptional activity. PSMD2 levels were significantly lower in AP and trended toward reduction in CP (Figure 6B). These overall suggest that both NFE2L1 protein abundance and its canonical transcriptional output are diminished in human pancreatitis. Similarly, staining of GCLC was significantly reduced in both AP and CP pancreatic resections compared to healthy controls (Figure 6C), and NFE2L1 and GCLC protein levels were significantly positively correlated across individual specimens (Pearson *r* = 0.5722, *p* = 0.0054) (Figure 6D), demonstrating that NFE2L1 and its downstream GSH synthesis program are likely co-reduced in human pancreatitis.

**Figure 6.**
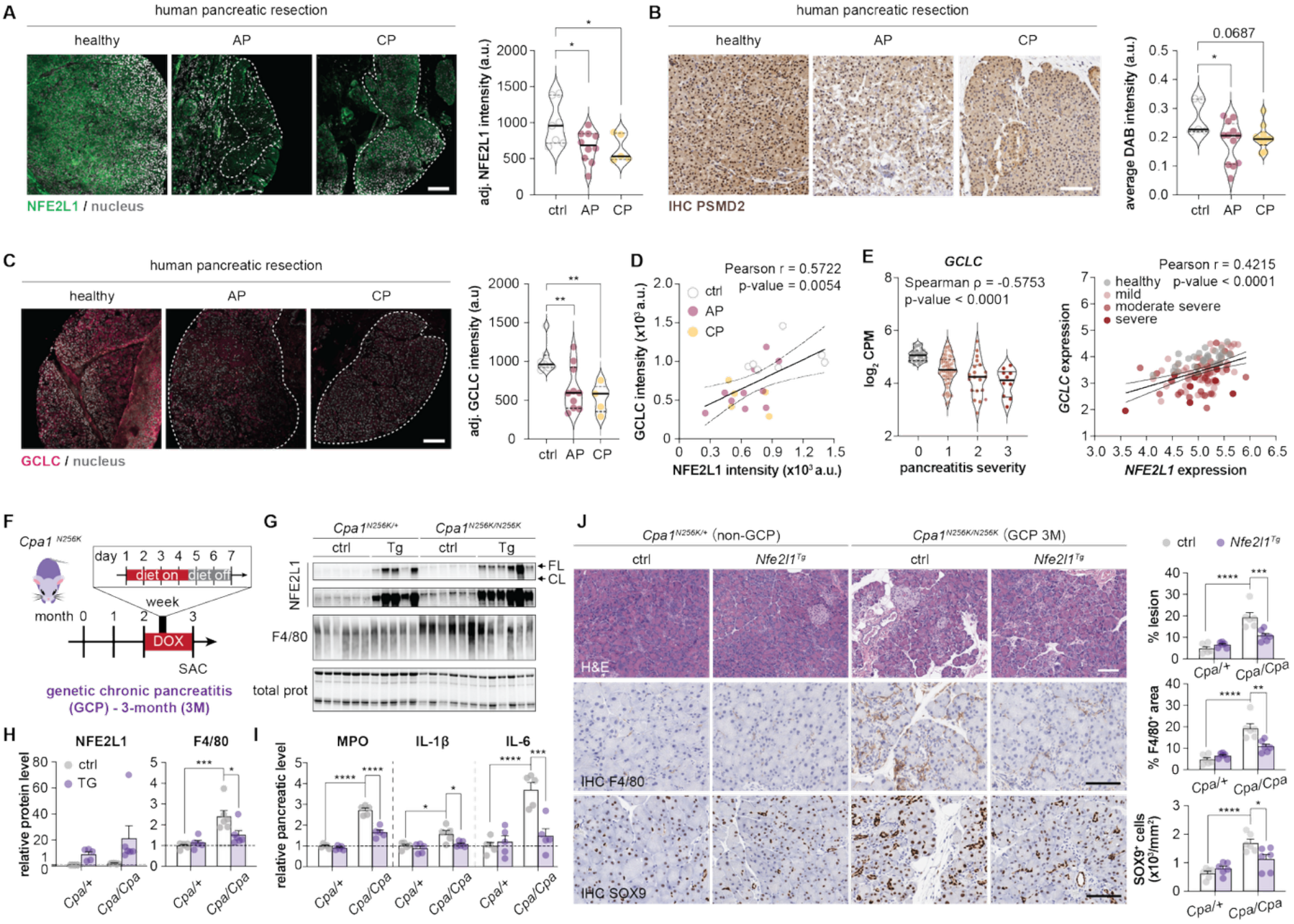
The NFE2L1-GCLC axis is diminished in human pancreatitis and its restoration ameliorates *Cpa1^N256K^*-mediated hereditary chronic pancreatitis. (**A**) Immunofluorescence staining of pancreatic resection specimens from healthy controls, acute pancreatitis (AP), and chronic pancreatitis (CP) human patients. Sections were stained with rabbit anti-NFE2L1 antibodies and Alexa Fluor 488-conjugated secondary antibodies (green), and nuclei were stained with DAPI (grey). Dotted lines delineate the parenchymal areas of the pancreata. Scale bar, 100µm. Quantification of background-subtracted NFE2L1 average fluorescence intensity was shown on the right. *n* = 5-10, *p*-values are indicated (unpaired two-tailed Welch’s t-test). Medians ± interquartile range are shown. (**B**) As in (**A**), but with IHC staining for PSMD2. *n* = 5-12. (**C**) As in (**A**), but stained with rabbit anti-GCLC antibodies and Alexa Fluor 488-conjugated secondary antibodies (magenta). *n* = 5-10. (**D**) Correlation between GCLC and NFE2L1 fluorescence intensity across individual human pancreatic resection specimens from (**A**) and (**C**), stratified by disease status. The straight line represents the simple linear regression fit and curved lines indicate 95% confidence intervals. (**E**) Correlation between *GCLC* expression and AP severity in human peripheral venous blood samples. *GCLC* expression is shown as log2-transformed counts per million (CPM). Median ± interquartile range are shown. Correlation between *GCLC* and *NFE2L1* expression (shown as log2 (TPM + 1)) across each sample, stratified by pancreatitis severity, was shown on the right. The straight line represents the simple linear regression fit and curved lines indicate 95% confidence intervals. (**F**) Experimental timeline for the *Cpa1^N256K^* GCP model bred with *Nfe2l1* transgene (*Rosa26(TRE-Nfe2l1*)). Doxycycline (DOX)-containing chow diet (100mg/kg) was administered beginning at 2 months of age to induce transgenic expression. Each week, mice were fed with DOX diet for 4 days (Monday morning to Friday morning) and then switched to normal chow for 3 days. All mice were sacrificed at 3 months of age. (**G**) Immunoblot analysis of pancreatic lysates collected in (**F**). Low and high exposures of the NFE2L1 blot were shown. (**H**) Densitometric analysis of (**G**). Normalized values were shown as fold change to the mean of *Cpa1^N256K/+^* controls. *n* = 5-6. (**I**) Quantification of MPO activity, IL-1β, and IL-6 levels in pancreatic lysates from *Cpa1^N256K/+^* or *Cpa1^N256K/N256K^* mice ± *Nfe2l1* Tg. Normalized levels were shown as fold change to the mean of *Cpa1^N256K/+^* controls. *n* = 5. (**J**) H&E, F4/80, and SOX9 staining, respectively, of pancreatic sections from 3-month-old *Cpa1^N256K/+^* or *Cpa1^N256K/N256K^* mice ± *Nfe2l1* Tg. Scale bar, 100μm. Quantifications were shown on the right. *n* = 6. For all bar charts, two-way ANOVA with Tukey’s multiple comparisons tests were performed, unless otherwise indicated.

To further investigate the relationship between NFE2L1 and pancreatitis severity in a larger human cohort, we analyzed a publicly available blood transcriptomic dataset from AP patients stratified by disease severity (73). *NFE2L1* expression in peripheral blood negatively correlated with pancreatitis severity (Spearman *ρ* = -0.1880, *p* = 0.0423) (Figure S9A), and *PSMD2*, which strongly co-expressed with *NFE2L1* (Pearson *r* = 0.8793, *p* < 0.0001) (Figure S9B), similarly showed a significant negative correlation with severity (Spearman *ρ* = -0.2488, *p* = 0.0068) (Figure S9C). Expression of a functional paralog, *NFE2L2*, showed the opposite pattern that positively correlates with pancreatitis severity (Spearman *ρ* = 0.3692, *p* < 0.0001) (Figure S9D). Consistently, *GCLC* expression negatively correlated with pancreatitis severity (Spearman *ρ* = -0.5753, *p* < 0.0001) (Figure 6E) and positively correlated with *NFE2L1* expression across all severity groups (Pearson *r* = 0.4215, *p* < 0.0001) (Figure 6E), but not with *NFE2L2* (Figure S9E), collectively suggesting that the reduction in *GCLC* observed in human pancreatitis likely reflects diminished NFE2L1 rather than NFE2L2 activity. Correlation matrix analysis revealed that *NFE2L1*, *GCLC*, *PSMD2*, and *PSMD11* were strongly positively correlated with each other, but negatively correlated with inflammatory markers including *CD177*, *MMP8*, *S100A12*, *MCEMP1*, and *ARG1* (Figure S9F), suggesting that the NFE2L1-driven proteasomal and GSH programs are inversely related to the inflammatory state in human AP. Furthermore, the top genes most strongly downregulated with increasing AP severity, *GCNT4*, CD40LG, *EEIG1*, and *CAMK4* (Spearman *ρ* < -0.60, all *p* < 0.0001) (Figure S9G), were all positively correlated with *NFE2L1* expression (Pearson *r* = 0.28 - 0.36, all *p* < 0.01) (Figure S9H), providing additional correlative support that *NFE2L1* expression tracks inversely with disease severity in human AP.

### NFE2L1 overexpression ameliorates hereditary chronic pancreatitis in a patient-derived CPA1 mutation model

Having found NFE2L1 protein diminished in human pancreatitis, we next asked whether restoring it could alter disease course in a preclinical mouse model driven by a causal mutation identified in humans that results in development of pancreatitis. The *CPA1 N256K* variant was originally identified in human hereditary chronic pancreatitis patients (20), and the corresponding knock-in *Cpa1^N256K^* mouse model recapitulates the human disease by causing misfolding and ectopic accumulation of CPA1 protein, leading to spontaneous development of CP beginning at approximately 3 months of age (23, 72). This direct genetic correspondence between mouse model and human disease enables us to evaluate the therapeutic potential of NFE2L1 reconstitution in a pre-clinically relevant setting. To this end, we introduced the *Nfe2l1* Tg transgene into *Cpa1^N256K/+^* or *Cpa1^N256K/N256K^* background and designed two independent cohorts to examine both the preventive and therapeutic potential of NFE2L1 overexpression, mirroring the clinical scenarios of early intervention before disease onset and treatment of established disease (Figures 6F, S10A).

In the preventive cohort, doxycycline was administered from 2 months of age, prior to the expected onset of pancreatitis, and mice were sacrificed at 3 months (Figure 6F). *Cpa1^N256K/N256K^* mice developed overt pancreatic injury and inflammation at this timepoint, as evidenced by significantly elevated pancreatic MPO activity, IL-1β, and IL-6 levels compared to heterozygous *Cpa1^N256K/+^* controls (Figure 6I). NFE2L1 Tg reconstitution significantly attenuated all three inflammatory markers in *Cpa1^N256K/N256K^* mice (Figure 6I), and resulted in markedly reduced F4/80 protein levels (Figures 6G-H). Histopathological analysis confirmed significantly less lesion, reduced macrophage infiltration, and suppression of ADM (Figure 6J) in *Nfe2l1* Tg;*Cpa1^N256K/N256K^* pancreata compared to non-Tg *Cpa1^N256K/N256K^* controls. At the molecular level, *Nfe2l1* Tg reconstitution significantly elevated pancreatic GCLC and SLC7A11 protein levels in *Cpa1^N256K^* pancreata at 3 months (Figures S10I-J), and total GSH content was increased in *Cpa1^N256K/+^*;Tg pancreata compared to controls (Figure S10K), confirming engagement of the NFE2L1-GCLC-GSH axis in this human mutation-based CP model.

In the therapeutic cohort, doxycycline was administered from 4 months of age, after the established onset of pancreatitis, and mice were sacrificed at 5 months (Figure S10A). Despite the more advanced disease state at the time of NFE2L1 induction, transgenic NFE2L1 still significantly reduced pancreatic MPO and IL-6 in *Cpa1^N256K/N256K^* mice (Figure S10B). Histopathological analysis confirmed significantly less lesion area, reduced macrophage infiltration, but unchanged SOX9-positive cell abundance in Tg pancreata (Figures S10C-H), conferring similar protective effects as observed in the preventive cohort. Total GSH content also increased in *Cpa1^N256K/+^*;Tg pancreata at 5 months (Figure S10K). Collectively, these findings demonstrate that NFE2L1 reconstitution confers both preventive and therapeutic benefits against a direct genetic model of human hereditary CP, establishing the NFE2L1-GCLC-GSH axis as a clinically promising therapeutic target for pancreatitis and its associated complications.

## Discussion

Here, we uncover a physiological role for NFE2L1 in PACs, where it couples the adaptive challenge during feeding to a GSH-centered ferroptosis defense program, which becomes indispensable during pancreatitis. These findings expand the biology of NFE2L1 beyond its canonical role in proteasome recovery. In PACs, NFE2L1 preferentially coordinates GSH metabolism and ferroptosis resistance rather than proteasome biogenesis, thereby preserving acinar cell integrity during physiological and pathophysiological challenges.

One central finding of this study is that NFE2L1 can be activated by lipid peroxidation-associated stress through a mechanism distinct from the canonical proteasome inhibition-driven bounce-back response. Feeding imposes a rapid increase in protein synthesis and secretion, accompanied by activation of the UPR and increased oxidative stress markers (Figures 1A, S1A-B). The temporal coincidence of these events with NFE2L1 activation, together with the ability of liproxstatin-1 to suppress NFE2L1 accumulation without affecting mTORC1 activation (Figures 4A-C), suggests that lipid peroxidation-associated stress contributes to NFE2L1 activation independently of anabolic signalling. In line with this, pharmacological induction of lipid peroxidation activated NFE2L1 without impairing proteasomal activity, and when combined with inhibition of chymotrypsin-like activity of the proteasome, NFE2L1 activation is further enhanced (Figures 4D-E, S7G-H). The observation that arachidonic acid, but not other FAs tested, activated NFE2L1 (Figures S7C-D) further supports a role for lipid peroxidation-associated signals in this process. How lipid peroxidation signals to NFE2L1 at the molecular level remains to be fully elucidated, but likely involves posttranslational modifications of NFE2L1 itself or its upstream regulators (DDI2, NGLY1, p97), representing an important direction for future investigation.

A conceptual advance emerging from this study is that NFE2L1 does not appear to execute a uniform transcriptional program across tissues. Rather, NFE2L1 functions as a context-dependent stress integrator. Its downstream outputs are prioritized according to the specific physiological or pathophysiological challenge encountered by a given cell type. In brown adipose tissue, retina, and brain, NFE2L1 predominantly supports proteasome biogenesis and proteostasis (28, 45, 56), whereas in the liver it coordinates adaptation to cholesterol overload and lipid-associated inflammation (27, 74). In contrast, PACs deploy a GSH-centered NFE2L1 transcriptional program that becomes indispensable during pancreatitis. This specialization is consistent with the profound depletion of pancreatic and circulating GSH observed in both experimental and human pancreatitis, the association of GSH pathway variants with pancreatitis susceptibility, and the therapeutic benefits of GSH supplementation in preclinical models (12, 75–77). Notably, despite robust NFE2L1 activation during pancreatic injury, NFE2L1 deficiency produced only modest effects on proteasomal activity and proteasome subunit expression (Figures S2F-G, S3C-E, S6C) while markedly impairing GSH metabolism and ferroptosis resistance (Figures 3,5). Together, these findings suggest that NFE2L1 adapts its transcriptional output to tissue-specific demands, thereby deploying distinct protective programs across organs.

A central mechanistic finding of this study is that GSH synthesis, rather than GPX4 regulation or proteasome biogenesis (46, 47), constitutes the principal NFE2L1 effector program underlying ferroptosis resistance in PACs. This GSH-dependent defense operates non-redundantly with that of its paralog NFE2L2/Nrf2. Our findings are consistent with and extend prior evidence linking NFE2L1 specifically to GSH regulation: *Nfe2l1*-deficient mouse embryonic fibroblasts show markedly reduced GSH and downregulation of GSH synthesis genes (78); GSH levels are reduced in *Nfe2l1*^−/−^ but not *Nfe2l2*^−/−^ fetal livers (79); and liver-specific NFE2L1 inactivation elevates MDA-associated lipid peroxidation (42). The non-redundancy between the two paralogs is further underscored by their different essentiality for development: germline *Nfe2l1*^−/−^ mice die *in utero* from severe oxidative stress and anemia, whereas *Nfe2l2*^−/−^ mice are viable and fertile (80), indicating that NFE2L1 fulfills indispensable antioxidant functions for which NFE2L2 cannot compensate. NFE2L2 also protects the exocrine pancreas, as pancreas-wide *Nfe2l2* ablation exacerbates caerulein- or ethanol/palmitoleic acid-induced injury, whereas its pharmacological activation attenuates disease severity (81). Despite intact NFE2L2 function, *Nfe2l1*^PAC^ KO PACs exhibit reduced GCLC abundance and diminished GSH content relative to controls (Figures 3E-H). Accordingly, NFE2L1-deficient PACs were hypersensitive to ferroptosis induction but were rescued by GSHee supplementation, whereas GCLC inhibition abolished the protective effect of NFE2L1 overexpression (Figures 5E, 5G). These findings establish the NFE2L1-GCLC-GSH axis as a central determinant of ferroptosis resistance in PACs.

Another interesting finding of this work is the consistent suppression of SOX9 by NFE2L1 across multiple models of pancreatitis (Figures 2D, 6J, S4D, S4K-L, S4Q-R, S5F-G, S5N-O) and in primary PACs challenged with caerulein (Figures S7I-K). Consistently, *Sox9* transcripts were elevated in *Nfe2l1*^PAC^ KO PACs but normalized by NFE2L1-CL re-expression, whereas digestive enzyme transcripts characteristic of differentiated PACs were reduced in KO PACs and restored by NFE2L1-CL (Figures 3B-C, S6C). As a master regulator of ADM, SOX9 induction in PACs represents a key early event in pancreatic epithelial reprogramming (49). By preserving GSH homeostasis and limiting ferroptotic and oxidative stress, NFE2L1 may reduce the cellular injury signals that promote dedifferentiation and SOX9 induction. Given the strong association between pancreatitis and increased PDAC risk, particularly in hereditary CP (2, 8), these findings raise the possibility that NFE2L1-mediated preservation of acinar cell identity could influence susceptibility to neoplastic transformation. Conversely, established PDAC may exploit NFE2L1 activity to maintain ferroptosis resistance, suggesting that the consequences of NFE2L1 modulation may present as a double-edged sword in the progression of pancreatic cancer.

The human relevance of our findings is supported at multiple levels. NFE2L1 and GCLC protein abundance are coordinately reduced in pancreatic specimens from patients with AP and CP, and blood transcriptomic analyses reveal that NFE2L1 and GCLC expression negatively correlate with disease severity while positively correlating with each another (Figures 6A-D, S9). NFE2L2, by contrast, exhibits the opposite relationship with disease severity, and GCLC expression does not correlate with NFE2L2 (Figures S9D-E), suggesting that GSH deficiency in human pancreatitis is likely linked to impaired NFE2L1 activity rather than compensatory activation of its paralog. The therapeutic relevance of this pathway is further supported by the preclinical *Cpa1*^N256K^ hereditary pancreatitis model, in which NFE2L1 reconstitution reduced inflammation, macrophage infiltration, and ADM while restoring GSH synthesis both before and after the onset of disease (Figures 6F-J, S10).

Several other aspects of this mechanism remain unresolved. While NFE2L1-deficient PACs display elevated ferroptosis-associated markers (Figure 4G) and liproxstatin-1 suppresses inflammatory cytokine secretion ex vivo (Figure 4I), definitive genetic evidence that ferroptosis is the dominant mode of acinar cell death in vivo during experimental pancreatitis remains to be established. Our human studies, based on pancreatic tissue immunostaining and peripheral blood transcriptomics, are correlative. Whether diminished NFE2L1 and GCLC in patients contribute directly to disease severity will require prospective clinical investigation. Nevertheless, the protective effects of NFE2L1 in the hereditary CP model with the same exact disease-causing mutation in humans add confidence to the potential of human relevance. It will be interesting to test whether NFE2L1 deficiency accelerates the onset or exacerbates the severity of CP in this model.

Current therapies for pancreatitis largely target downstream consequences of tissue injury, including inflammation, pain, and fibrosis (5, 8, 82). In contrast, the NFE2L1-GCLC-GSH axis operates at the level of acinar cell stress adaptation itself, representing a fundamentally upstream disease-modifying mechanism. Small-molecule activators of NFE2L1 transcriptional activity have recently been identified (83). Whether such compounds can engage the NFE2L1-GCLC-GSH axis in PACs and protect against experimental pancreatitis remains to be tested, and may offer a promising translational avenue. In addition, the transgenic model used here expresses full-length NFE2L1, which still requires endogenous processing for transcriptional activation. Because excessive accumulation of unprocessed NFE2L1 has been linked to cellular toxicity (84), therapeutic approaches based on full-length NFE2L1 may be constrained by dose-dependent adverse effects. Future studies employing constitutively active NFE2L1 variants that bypass the requirement for proteolytic processing, or PAC-targeted AAV-based delivery systems, may provide more precise and therapeutically feasible approaches for activating this pathway.

## Methods

### Sex as a biological variable

Only male mice were used to minimize animal numbers, as male and female mice exhibit comparable pancreatic injury, fibrosis, and recovery in CIAP models (85). Whether this NFE2L1-dependent mechanism operates equivalently in female mice remains to be determined.

### Quantification and statistical analysis

Statistical analyses were performed in GraphPad Prism v11.1.0, except for RNA-seq data, which were analyzed with DESeq2. The statistical test, sample size, and significance thresholds for each experiment are stated in the corresponding figure legend. Unless otherwise indicated, bar charts display mean + SEM with individual data points overlaid; data from human specimens are displayed as median ± interquartile range. Comparisons of two groups were performed by unpaired two-tailed Student’s t-test or Welch’s t-test, as specified in each legend, with Welch’s correction applied where variances were unequal. Comparisons across more than two groups used one-way or two-way ANOVA followed by Dunnett’s or Tukey’s multiple-comparisons test as indicated; where groups are annotated with letters, groups sharing the same letter are not significantly different (*p* > 0.05). Correlations were assessed by Pearson’s correlation coefficient (r) for continuous variables and Spearman’s rank correlation coefficient (ρ) for ordinal severity scores, with simple linear regression fits and 95% confidence intervals shown. Dose-response relationships were fit by four-parameter logistic regression, and IC50 values are reported with 95% confidence intervals shown as shaded areas. For each experiment, n denotes the number of individual mice for in vivo studies, the number of independent biological replicates for cell-based studies, and the number of patients for analyses of human specimens, as defined in the corresponding legend; where duplicate tissue microarray cores were available for a specimen, their values were averaged before analysis. Where data were combined across independent cohorts, values were normalized to the mean of the control group within each cohort before pooling. Sample sizes were determined on the basis of prior experience with these models and the effect sizes observed in pilot experiments; no formal power calculation was performed. Animals were randomly assigned to treatment groups within genotype, and histological quantification was performed on de-identified image files, blinded to genotype, treatment, and clinical diagnosis. NFE2L1 abundance was confirmed by immunoblot in every animal, in both the loss- and gain-of-function models, before inclusion. Samples were excluded from analysis when protein or RNA was degraded, when lysates were visibly turbid owing to adipose contamination, or when little or no parenchymal area could be located in the histology section or core. Statistical significance was defined as * *p* < 0.05, ** *p* < 0.01, *** *p* < 0.001, **** *p* < 0.0001.

### Study approval

All experimental procedures involving animals were approved by the HSPH Institutional Animal Care and Use Committee (IACUC) and were conducted in accordance with approved institutional protocols. Studies with human pancreatic resections followed the institutional guidelines of and was approved by the Human Studies Institutional Review Board (IRB) of Beth Israel Deaconess Medical Center (BIDMC, IRB protocol no. 2025P000255).

## Data availability

Raw and processed RNA-sequencing data have been deposited and is publicly available at the NCBI Gene Expression Omnibus (GEO) under accession number GSE355896.

Detailed methods are provided in Supplemental Methods. Details for key resources and reagents are provided in Supplemental table S3.

## Author contributions

Z.C., B.P.G., and G.S.H. conceptualized and supervised the study. Z.C. and G.S.H. wrote the manuscript. F.C. and O.H.Y. provided human pancreatitis samples. K.E.I. oversaw the mouse experiments, and G.Y.L. and S.D. oversaw the cell-culture experiments. B.P.G. and S.K. were responsible for Fig. 1A, 1C, Supplemental Fig. S1B-C. A.C.B. was responsible for Supplemental Fig. S1D-E, and the initial transcriptomic data collection for Fig. 3A-D, Supplemental Fig. S6A-C. Z.C. was responsible for Figs. 1D, 1G; 3A-D; 4A-F, 4H; 5A-B, 5D-H; 6A-E; Supplemental Figs. S2A-G; S6A-C; S7A-H; S9; S10A-B. Z.C. and J.E.F. were responsible for Figs. 1B; 2; 3E-J; 4G; 6I-J; Supplemental Figs. S1A; S2H-K; S3A-I; S4; S5; S6D-F; S10C-H, S10K; Z.C. and E.S.K. were responsible for Figs. 1E-F; 4I-J; 6F-H; Supplemental Figs. S3J-K; S7I-K; S8; S10I-J. Z.C., J.E.F., and E.S.K. were responsible for Supplemental Fig. S1F-J. Z.C., Y.L., and S.T.H. were responsible for Fig. 5C.

## AI disclosure

Artificial intelligence tools were used in the preparation of this manuscript as follows. Claude (Opus 5, Anthropic) and ChatGPT (GPT-6 Luna, OpenAI) was used between Oct 1^st^, 2026 and Dec 17^th^, 2026 for language editing of the manuscript text, for formatting of the reference list, and for verification of figure source data, including proof checking statistics, densitometry normalization, and dose-response curve fits from the corresponding raw data files. No AI tool was used to generate or modify any figure, image, or graph. The authors evaluated all AI-generated output, verified it against the primary data and the cited literature, and take full responsibility for the integrity and accuracy of the work.

## Acknowledgements

We extend our gratitude to all members of the Hotamışlıgil laboratory, past and present, for their valuable discussion throughout the course of this project. We thank Inken M. Beck for kindly providing breeding colonies of mice carrying floxed *Ddi2* alleles. We thank Miklós Sahin-Tóth and Andrea Geisz-Fremy for generously providing the *Cpa1 N256K* mouse model, and Teri Bowman of Histology Service Limited for expert assistance with tissue microarray construction and antibody optimization for immunohistochemistry. We are particularly grateful to Levent Akyürek, Jessalyn Ubellacker, and Chih-Hao Lee for their invaluable feedback and scientific discussions. We also would like to acknowledge former laboratory members, Scott Widenmaier and Alexander Bartelt for their foundational contributions in constructing the *Nfe2l1* loss- and gain-of-function mouse alleles used in this study, and Kacey Prentice and Güneş Parlakgül for their critical review of and constructive feedback on the manuscript.

