## Supplemental figures 1-10 and Supplemental Methods for "NFE2L1/Nrf1 promotes ferroptosis resistance in pancreatic acinar cells during pancreatitis by regulating glutathione synthesis"


**Cao et al**


#### Supplemental Information

Figures S1–S10
Supplemental Methods

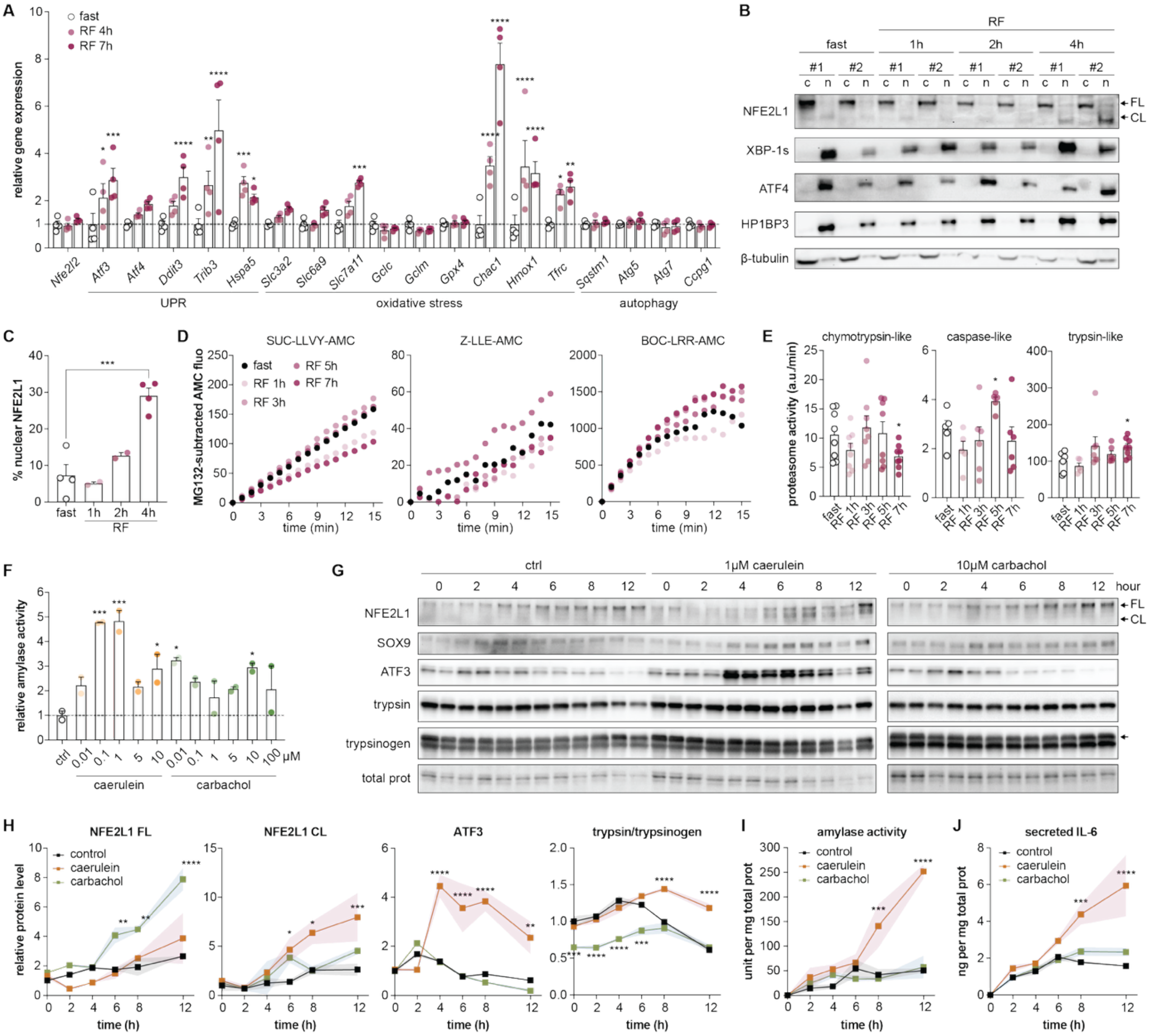


**Supplemental Figure 1. NFE2L1 is proteolytically activated in postprandial pancreas.** (**A**) Gene expression analysis of a subset of stress response components in pancreatic lysates from 16h-fasted or refed mice at the indicated time points, presented as an extended version of **Fig.1B**. Expression levels were normalized to the mean of 16h-fasted controls and shown as the fold change, $n = 4$. (**B**) Immunoblot analysis of cytosolic (c) and nuclear (n) fractions from pancreata of 16h-fasted or refed mice at the indicated time points, representing an independent fractionation experiment from that shown in **Fig.1C**. Fractions were probed with antibodies against NFE2L1, XBP-1s, ATF4, and heterochromatin protein 1 binding protein 3 (HP1BP3) as a nuclear marker, and β-tubulin as a cytosolic marker. Arrows indicate the full-length (FL) and cleaved (CL) forms of NFE2L1. (**C**) Densitometric analysis of nuclear NFE2L1 in (**B**), shown as the percentage to total NFE2L1 detected in nuclear and cytosolic fractions combined, $n$ = 2-4. The 16h-fasted and 4h-refed data were shown in **Fig.1C**. (**D**) Kinetics of proteasomal chymotrypsin-like, caspase-like, and trypsin-like activities in pancreatic lysates of fasted or refed mice at the indicated time points. Reactions were monitored for 15 minutes and corrected by subtracting the signal from MG132-treated samples. Dots indicate mean values. Chymotrypsin-like, $n = 8$; caspase-like, $n$ = 5-6; trypsin-like, $n$ = 5-8. (**E**) Proteasomal activities in pancreatic lysates from 16h-fasted or refed mice at the indicated time points, derived from the reaction slopes in (**D**). (**F**) Quantification of amylase activity in conditioned medium of wild-type PACs 4 hours after the addition of vehicle control (DMSO) or gradient doses of caerulein or carbachol. Activity values were first normalized to total protein levels of cell lysates quantified with BCA and subsequently to the mean value of vehicle-treated controls. $n = 2$. (**G**) Immunoblot analysis of NFE2L1, SOX9, ATF3, trypsin, and trypsinogen (indicated by the arrow) in PACs treated with vehicle control, 1 μM caerulein, or 10 μM carbachol for the indicated duration. (**H**) Densitometric analysis of NFE2L1-FL, NFE2L1-CL, ATF3, and trypsin/trypsinogen ratio levels in (**G**). Total protein-adjusted densitometry values were subsequently normalized to the mean value of vehicle-treated controls at time point 0. $n = 2$. Dots indicate mean values and shaded regions represent SEM. (**I**) Quantification of amylase activity in conditioned media from PACs treated as in (**G**). Activity values were normalized to total protein levels of cell lysates quantified with BCA. $n = 2$. (**J**) As in (**I**), but with quantification of IL-6 levels in conditioned media by ELISA.

For all bar charts, two-way ANOVA with Dunnett's multiple comparisons tests were performed, unless otherwise indicated.

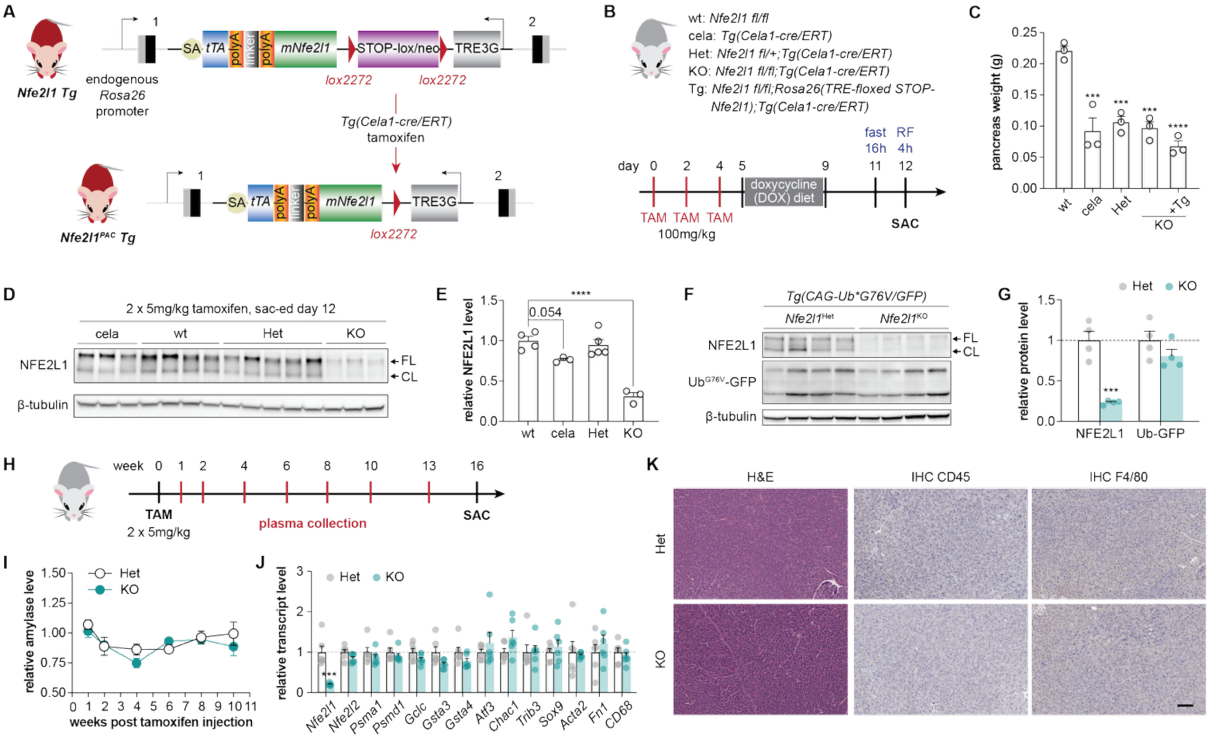


**Supplemental Figure 2. Validation of tamoxifen-inducible *Tg(Cela1-cre/ERT)*-mediated conditional deletion of *Nfe2l1*.** (**A**) Schematic illustration of the conditional *Nfe2l1* transgenic (Tg) allele at the endogenous *Rosa26* locus and tamoxifen-inducible *Tg(Cela1-cre/ERT)*-mediated recombination strategy. Expression of the *Nfe2l1* transgene is driven by the tetracycline-inducible *TRE3G* promoter but is prevented by a *lox2272*-flanked STOP cassette located upstream of the transgene. Tamoxifen administration induces excision of the STOP cassette and enables PAC-specific expression of *Nfe2l1* upon doxycycline (DOX)-containing diet feeding. (**B**) Experimental timeline for tamoxifen-induced recombination used to generate PAC-specific *Nfe2l1* heterozygous (Het), knockout (KO), and overexpression (Tg) mice for (**C**). *Nfe2l1 fl/fl* (wild-type) and *Tg(Cela1-cre/ERT)* (cela) mice were also included as independent controls. All mice received three injections of tamoxifen (100 mg/kg). $Nfe2l1^{\text{PAC}}$ Tg mice were fed DOX-containing chow diet from day 5 to day 9 to induce transgene expression. All mice were fasted for 16 h and refed for 4 h prior to tissue collection on day 12. (**C**) Pancreas weights from the animal models described as in (**B**). $n = 3$. (**D**) Immunoblot analysis of pancreatic lysates from *Tg(Cela1-cre/ERT)* (cela), *Nfe2l1 fl/fl* (wt), *Nfe2l1 fl/+;Tg(Cela1-cre/ERT)* (Het), and *Nfe2l1 fl/fl;Tg(Cela1-cre/ERT)* (KO) mice administered with two injections (day 0 and 2) of tamoxifen (5 mg/kg). All mice were fasted for 16 h and refed for 4h prior to tissue collection. (**E**) Densitometric analysis of total NFE2L1 protein levels in (D). Raw values were first normalized to β-tubulin and subsequently to the mean value of wild-type controls. $n$ = 3-5. (**F**) Immunoblot analysis of NFE2L1 and GFP in pancreatic lysates from *Tg(CAG-Ub*G76V/GFP)* mice crossed into $Nfe2l1^{\text{PAC}}$ Het or KO backgrounds. Mice were administered with two injections of tamoxifen (5 mg/kg) on day 0 and 2, fasted for 16h, and refed for 4h prior to tissue collection at day 4. $\text{Ub}^{\text{G76V}}$-GFP levels serve as a proxy for proteasomal degradation activity. (**G**) Densitometric analysis of NFE2L1 and Ub-GFP protein levels in (**F**). Raw values were first normalized to β-tubulin and subsequently to the mean value of Het controls. $n = 4$. Two-way ANOVA with Sidak's multiple comparisons test was performed. (**H**) Experimental timeline for longitudinal monitoring of $Nfe2l1^{\text{PAC}}$ Het and KO mice following tamoxifen administration (2 × 5 mg/kg at week 0). Plasma was collected at the indicated time points and mice were sacrificed at 16 weeks. (**I**) Quantification of plasma amylase levels in $Nfe2l1^{\text{PAC}}$ Het and KO mice at the indicated weeks post-tamoxifen injection, collected as in (**H**). Values were normalized to the mean value of *Nfe2l1 fl/fl* wild-type controls at week 1. n = 6-8. Dots indicate mean values and error bars represent SEM. (**J**) Gene expression analysis of a subset of stress response and exocrine pancreas pathology genes in pancreatic lysates from $Nfe2l1^{\text{PAC}}$ Het or KO mice harvested as in (**H**). Expression levels were normalized to the mean value of Het controls and shown as fold change. $n = 6$. Two-way ANOVA with Sidak's multiple comparisons test was performed. (**K**) H&E, CD45 IHC, and F4/80 IHC staining of pancreatic sections from $Nfe2l1^{\text{PAC}}$ Het or KO mice harvested as in (**H**). Scale bar, 100 µm.

For all bar charts, two-way ANOVA with Dunnett's multiple comparisons tests were performed, unless otherwise indicated.

3

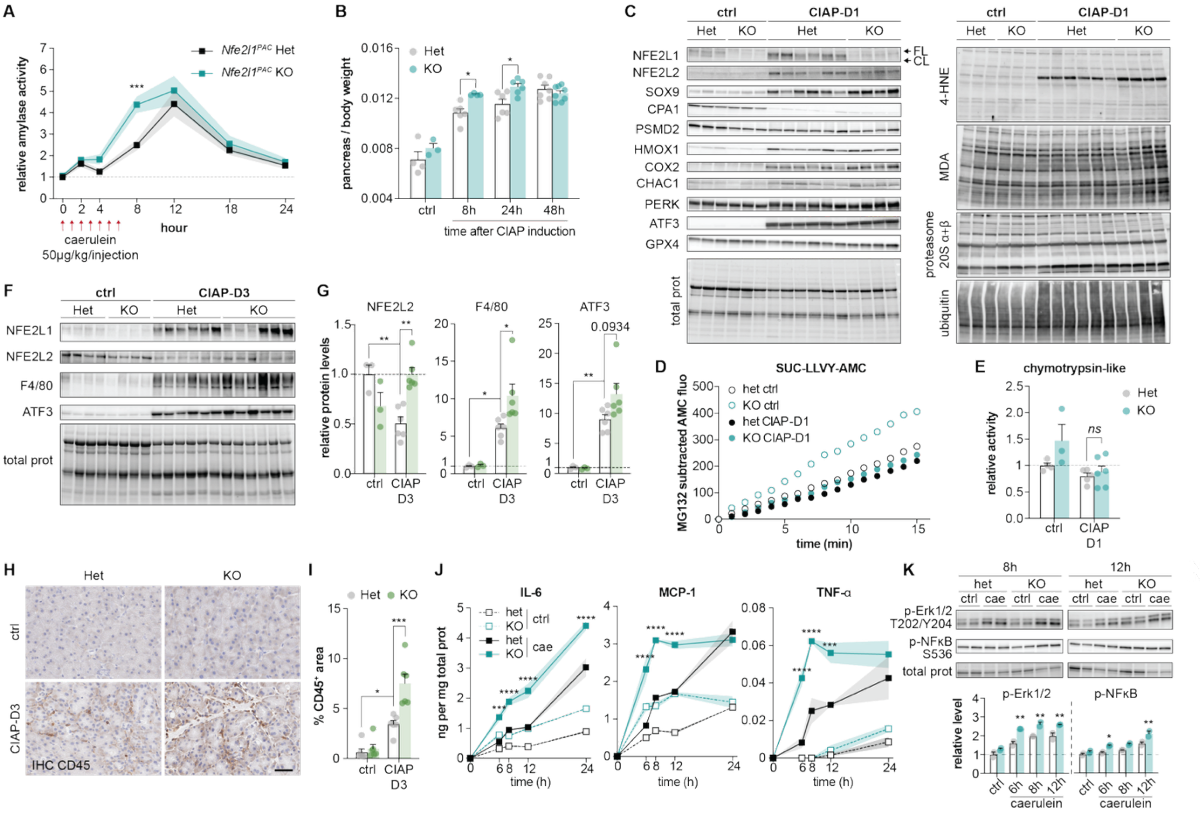


**Supplemental Figure 3. Extended characterization of CIAP in *Nfe2l1*-deficient animals.** (**A**) Quantification of plasma amylase activity in $Nfe2l1^{PAC}$ Het and KO mice following CIAP (detailed as in **Fig. 2A**). Seven hourly intraperitoneal injections of caerulein (50 µg/kg) was administered as indicated by red arrows. Values were normalized to the mean value of Het controls at time 0 and shown as relative fold changes. $n = 6$. Two-way ANOVA with Sidak's multiple comparisons test was performed. Dots indicate mean values and shaded regions represent SEM. (**B**) As in (**A**), pancreas-to-body weight ratios in $Nfe2l1^{PAC}$ Het and KO mice at the indicated time points upon CIAP induction. $n$ = 4-8. (**C**) Extended immunoblot analysis of D1-pancreatic lysates from $Nfe2l1^{PAC}$ Het and KO mice with vehicle treatment (ctrl) or CIAP (supplemental to **Fig. 2D** and **4G**). Also shown are uncropped immunoblots for 4-hydroxynonenal (HNE) adducts, malondialdehyde (MDA) adducts, proteasome 20S α+β subunits, and ubiquitin based on the same lysates. (**D**) Kinetics of proteasomal chymotrypsin-like activity in D1-pancreatic lysates from $Nfe2l1^{PAC}$ Het or KO mice with ctrl treatment or CIAP. Reactions were monitored for 15 minutes and corrected by subtracting the signal from MG132-treated samples. Dots indicate mean values. $n$ = 3-6. (**E**) Proteasomal chymotrypsin-like activity derived from the reaction slopes in (**D**). Values were normalized to the mean value of Het controls. $n$ = 3-6. (**F**) Immunoblot analysis of NFE2L1, NFE2L2, F4/80, and ATF3 in D3-pancreatic lysates from $Nfe2l1^{PAC}$ Het or KO mice with ctrl treatment or CIAP, collected as described in **Fig. 2A**. The re-appearance of NFE2L1 in $Nfe2l1^{PAC}$ KO samples likely reflects immune cells infiltration. (**G**) Densitometric analysis of NFE2L2, F4/80, and ATF3 protein levels in (**F**). Raw values were first normalized to total protein and subsequently to the mean value of Het controls. $n$ = 3-6. (**H**) Immunohistochemical (IHC) staining for CD45 in D3-pancreatic sections from $Nfe2l1^{PAC}$ Het or KO mice with ctrl treatment or CIAP. Scale bar, 50 µm. (**I**) Quantification of percent CD45-positive area in (**H**). $n = 6$. (**J**) Quantification of IL-6, TNF-α, and MCP-1 levels in conditioned medium from primary PACs isolated from $Nfe2l1^{PAC}$ Het or KO mice and treated with vehicle control or 1 µM caerulein for the indicated durations. Cytokine levels were quantified by ELISA and normalized to total protein of cell lysates quantified with BCA. $n = 2$. Dots indicate mean values and shaded regions represent SEM. (**K**) Immunoblot analysis of phospho-Erk1/2 and phospho-NFκB in primary PACs isolated from $Nfe2l1^{PAC}$ Het or KO mice and treated with vehicle control or 1 µM caerulein for the indicated durations. Densitometric analysis is shown below. Raw values were first normalized to total protein and subsequently to the mean value of Het controls at time 0. $n = 2$. Two-way ANOVA with Sidak’s multiple comparisons test was performed.

For all bar charts, two-way ANOVA with Tukey’s multiple comparisons tests were performed, unless otherwise indicated.

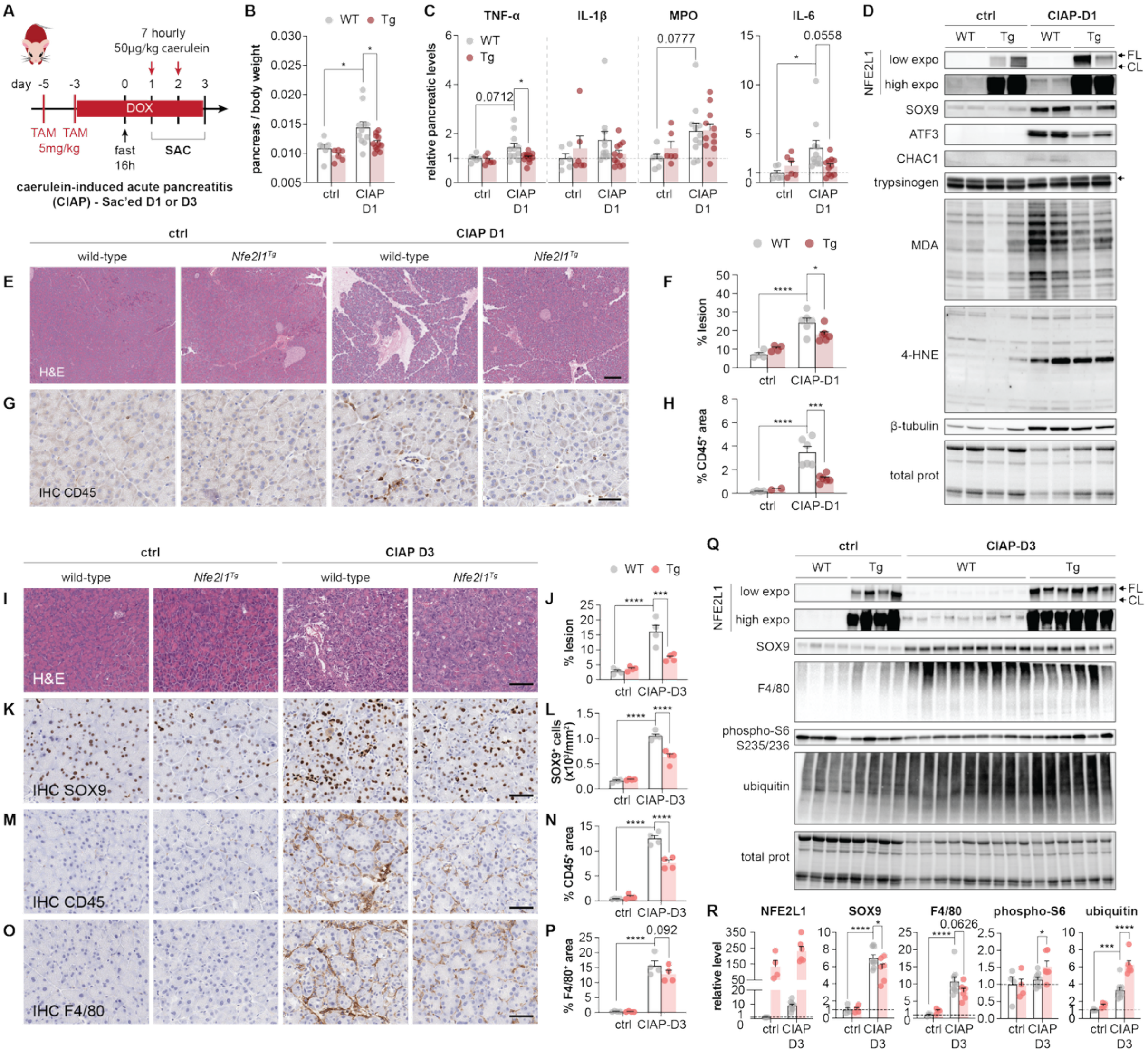



**Supplemental Figure 4. Conditional NFE2L1 overexpression protects against CIAP.** (**A**) Experimental timeline for CIAP in wild-type (WT) and $Nfe2l1^{\text{PAC}}$ Tg mice. Mice received two injections of tamoxifen (5 mg/kg), followed with DOX-containing chow diet (100mg/kg) for 3 days to induce transgene expression. Mice were fasted for 16h and refed for 4h prior to 7 hourly intraperitoneal injections of caerulein (50 µg/kg). Pancreatic tissues were collected 8h after the first caerulein injection (day 1, D1). Separately, mice received 7 hourly injection of caerulein (50 µg/kg) per day for two consecutive days, and samples were harvested 48h after the first injection (day 3, D3). (**B**) Pancreas-to-body weight ratios in WT and $Nfe2l1^{\text{PAC}}$ Tg mice with vehicle treatment (ctrl) or CIAP, with samples harvested on D1. Data was combined from two independent cohorts. *n* = 6-11. (**C**) Quantification of TNF-α, IL-1β, IL-6 levels and MPO activity in D1-pancreatic lysates from WT and $Nfe2l1^{\text{PAC}}$ Tg mice with ctrl treatment or CIAP. Values were normalized to total protein content quantified with BCA and subsequently to the mean value of WT controls. *n* = 6-11. (**D**) Immunoblot analysis of D1-pancreatic lysates from WT and $Nfe2l1^{\text{PAC}}$ Tg mice with ctrl treatment or CIAP. Arrows indicate the trypsinogen band. (**E**) H&E staining of D1-pancreatic sections from WT or $Nfe2l1^{\text{PAC}}$ Tg mice with ctrl treatment or CIAP. Scale bar, 200 µm. (**F**) Quantification of interstitial lesion area in (**E**), calculated as non-parenchymal pancreatic area normalized to total pancreatic area. *n* = 4-6. (**G**) As in (**E**), but with IHC staining for CD45. Scale bar, 50 µm. (**H**) Quantification of CD45-positive area in (**G**), normalized to total pancreatic area. *n* = 2 for Tg control group, *n* = 4-6 for all other groups. (**I, K, M, O**) H&E, SOX9, CD45, F4/80 staining, respectively, of D3-pancreatic sections from WT or $Nfe2l1^{\text{PAC}}$ *Tg* mice with ctrl treatment or CIAP. Scale bar for (**I**), 100 µm. Scale bar for (**K, M, O**), 50 µm. Quantification of lesion area, SOX9-positive cells per area, CD45-positive area, F4/80-positive area are shown in (**J**), (**L**), (**N**), and (**P**), respectively. *n* = 4. (**Q**) Immunoblot analysis of D3-pancreatic lysates from WT and $Nfe2l1^{\text{PAC}}$ Tg mice with ctrl treatment or CIAP. (**R**) Densitometric analysis of NFE2L1, SOX9, F4/80, phospho-S6, and ubiquitin protein levels in (**Q**). Raw densitometry values were first normalized to total protein and subsequently to the mean value of WT controls. *n* = 4-9.

For all bar charts, two-way ANOVA with Tukey’s multiple comparisons tests were performed, unless otherwise indicated.

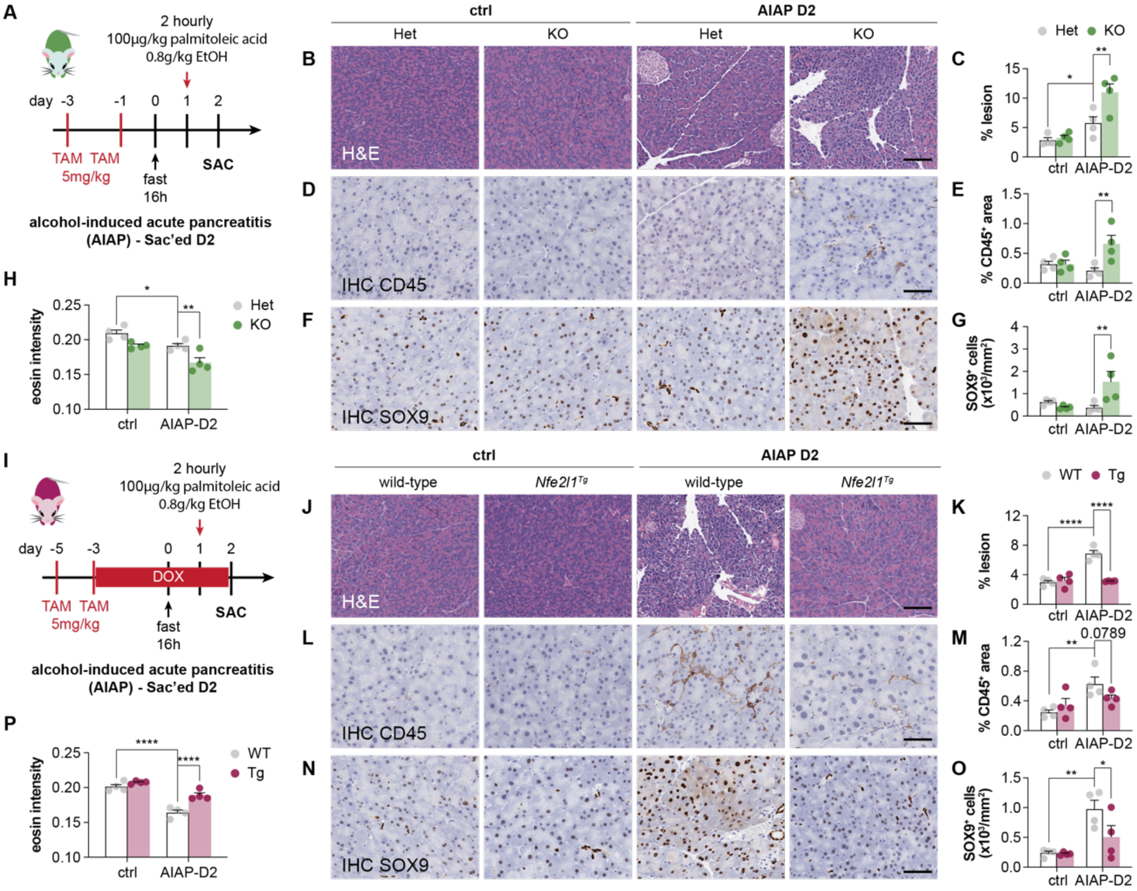


**Supplemental Figure 5. NFE2L1 protects PACs against AIAP.** (**A**) Experimental timeline for AIAP in $Nfe2l1^{PAC}$ Het and KO mice. Mice were administered twice with tamoxifen (5 mg/kg), fasted for 16h, and received 2 hourly intraperitoneal injections of POA (100 µg/kg) combined with ethanol (0.8 g/kg). Pancreatic tissues were collected 24h after the first alcohol/POA injection (AIAP-D2). (**B**) H&E staining of D2-pancreatic sections from $Nfe2l1^{PAC}$ Het or KO mice with ctrl treatment or AIAP. Scale bar, 100 µm. (**C**) Quantification of interstitial lesion area in (**B**), calculated as non-parenchymal pancreatic area normalized to total pancreatic area. $n = 4$. (**D**) As in (**B**), but with IHC staining for CD45. Scale bar, 50 µm. (**E**) Quantification of CD45-positive area in (**D**), normalized to total pancreatic area. $n = 4$. (**F**) As in (**D**), but with IHC staining for SOX9. Scale bar, 50 µm. (**G**) Quantification of SOX9-positive cell density per area in (**F**). $n = 4$. (**H**) Quantification of eosin intensity in D2-pancreatic sections from $Nfe2l1^{PAC}$ Het or KO mice with ctrl treatment or AIAP, as a proxy for acinar cell integrity. $n = 4$. (**I**) Experimental timeline for AIAP in wild-type and $Nfe2l1^{PAC}$ Tg mice, as in (**A**) but with DOX-containing chow diet (100 mg/kg) administered for 3 days to induce transgene expression. (**J-P**) As in (**B-H**), respectively, but with wild-type or $Nfe2l1^{PAC}$ Tg mice with ctrl treatment or AIAP.

For all bar charts, two-way ANOVA with Tukey's multiple comparisons tests were performed, unless otherwise indicated.

9

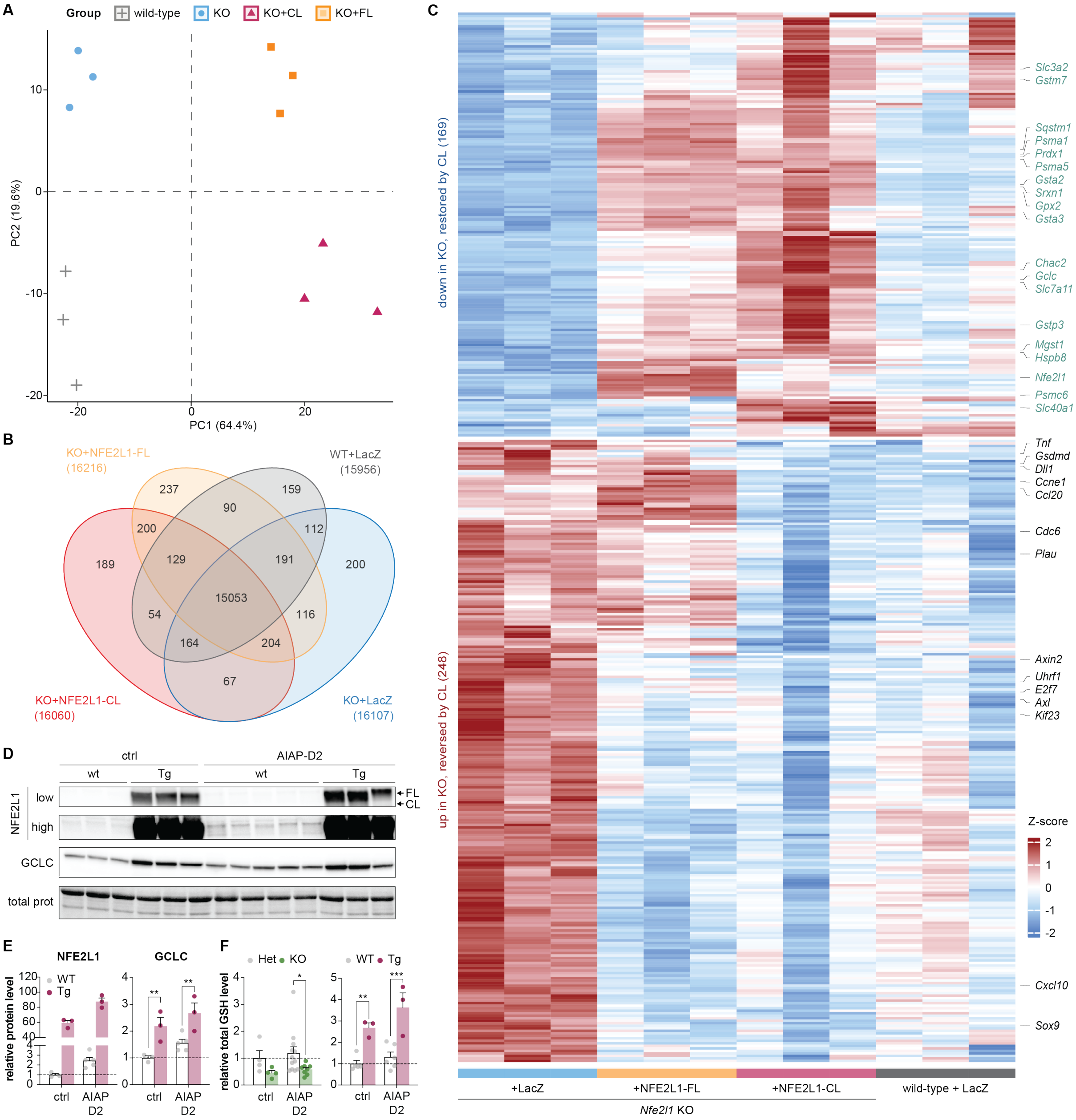



**Supplemental Figure 6. NFE2L1 regulates glutathione synthesis in PACs.** (**A**) Principal component analysis (PCA) of transcriptomic profiles from primary PACs described as in Fig. 3A, based on variance-stabilized read counts. Each data point represents an independent biological replicate. (**B**) Four-way Venn diagram showing the overlap of expressed genes across indicated genotypes. Total number of expressed genes (detected in at least one replicate per group) in each group is indicated in parentheses. (**C**) Heatmap of genes downregulated ($n = 169$) or upregulated ($n = 248$) in $Nfe2l1^{PAC}$ KO PACs and reversed by NFE2L1-CL, as highlighted in Fig. 3B, across $Nfe2l1^{PAC}$ KO PACs transduced with adenoviruses expressing LacZ control, full-length (FL) NFE2L1, or the cleaved (CL) transcriptionally active form of NFE2L1, and wild-type controls transduced with LacZ. Gene expression values are presented as row-scaled Z-scores of variance-stabilized read counts. Genes were grouped by direction of change and ordered within each group by hierarchical clustering (average linkage, Euclidean distance). (**D**) Immunoblot analysis of NFE2L1 (low and high exposure) and GCLC in D2-pancreatic lysates from wild-type (wt) or $Nfe2l1^{PAC}$ Tg mice with control treatment or AIAP, collected as in **Supplemental Fig. 5I**. (**E**) Densitometric analysis of NFE2L1 and GCLC protein levels in (**D**). Raw values were first normalized to total protein and subsequently to the mean value of wild-type controls. $n = 3\text{-}5$. (**F**) Quantification of total glutathione (GSH) levels by DTNB in pancreatic lysates from $Nfe2l1^{PAC}$ Het or KO mice with ctrl treatment or AIAP ($n = 4\text{-}12$), wild-type or $Nfe2l1^{PAC}$ Tg mice with ctrl treatment or AIAP ($n = 3\text{-}6$). Values were first normalized to total protein quantified with BCA and subsequently to the mean value of the respective control groups.

For all bar charts, two-way ANOVA with Tukey’s multiple comparisons tests were performed, unless otherwise indicated.

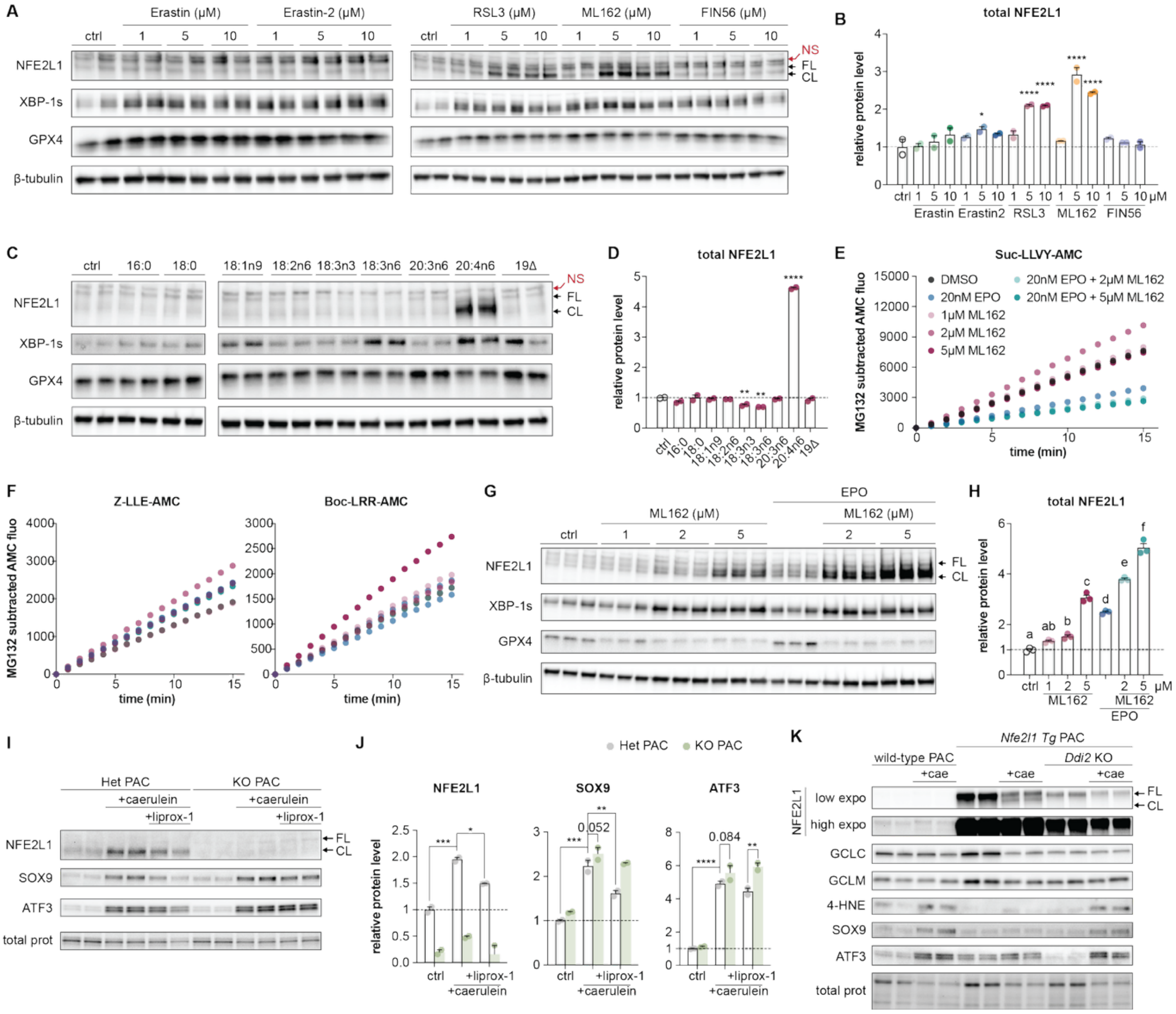


**Supplemental Figure 7. NFE2L1 is activated by lipid peroxidation.** (**A**) Immunoblot analysis of NFE2L1, XBP-1s, and GPX4 in 266-6 pancreatic acinar cells treated for 3 hours with increasing concentrations of different lipid peroxidation/ferroptosis-inducing drugs (erastin, erastin-2, RSL3, ML162, or FIN56). All cells were switched to 1g/L glucose DMEM full media 24 hours prior to drug treatment. NS indicates a non-specific band. (**B**) Densitometric analysis of total NFE2L1 protein levels in (**A**). Raw values were first normalized to β-tubulin and subsequently to the mean value of vehicle controls. $n = 2$. One-way ANOVA with Dunnett's multiple comparisons test was performed. (**C**) As in (**A**), but with immunoblot analysis of NFE2L1, XBP-1s, and GPX4 in cells treated with vehicle control or the indicated fatty acids at 500 µM for 3 hours. (**D**) As in (**B**), but with densitometric analysis of total NFE2L1 protein levels from (**C**). One-way ANOVA with Dunnett's multiple comparisons test was performed. (**E**) Kinetics of proteasomal chymotrypsin-like activity in 266-6 pancreatic acinar cells treated with DMSO (vehicle control), ML162, or ML162 combined with 20 nM epoxomicin (EPO) as indicated. Reactions were monitored for 15 minutes and corrected by subtracting the signal from MG132-treated samples. Dots indicate mean values. $n = 3$. The reaction slopes were calculated and shown in **Fig. 4E**. (**F**) As in (**E**), but with kinetics of proteasomal caspase-like and trypsin-like activities quantified using the fluorogenic AMC-conjugated peptide substrates Z-LLE and Boc-LRR, respectively. (**G**) As in (**A**), but with immunoblot analysis in 266-6 PACs treated for 3 hours with different concentrations of ML162 or ML162 combined with 20 nM EPO. (**H**) As in (**B**), but with densitometric analysis of total NFE2L1 protein levels in (**G**). Groups sharing the same letter are not significantly different (one-way ANOVA with Tukey's multiple comparisons test). (**I**) Immunoblot analysis of NFE2L1, SOX9, and ATF3 in primary PACs isolated from $\textit{Nfe2l1}^{PAC}$ Het or KO mice and treated with 1 µM caerulein with or without liproxstatin-1 (10 µM) for 8 hours. Total protein levels visualized by TGX stain-free blotting (Bio-Rad) served as loading controls. (**J**) Densitometric analysis of NFE2L1, SOX9, and ATF3 protein levels in (**I**). Raw values were first normalized to total protein and subsequently to the mean value of Het controls. $n = 2$. Two-way ANOVA with Tukey's multiple comparisons test was performed. (**K**) As in (**I**), but with immunoblot analysis of wild-type, $\textit{Nfe2l1}^{PAC}$ Tg, and $\textit{Ddi2}^{PAC}$ KO;$\textit{Nfe2l1}^{PAC}$ Tg PACs treated with vehicle control or 1 µM caerulein for 12 hours.

12

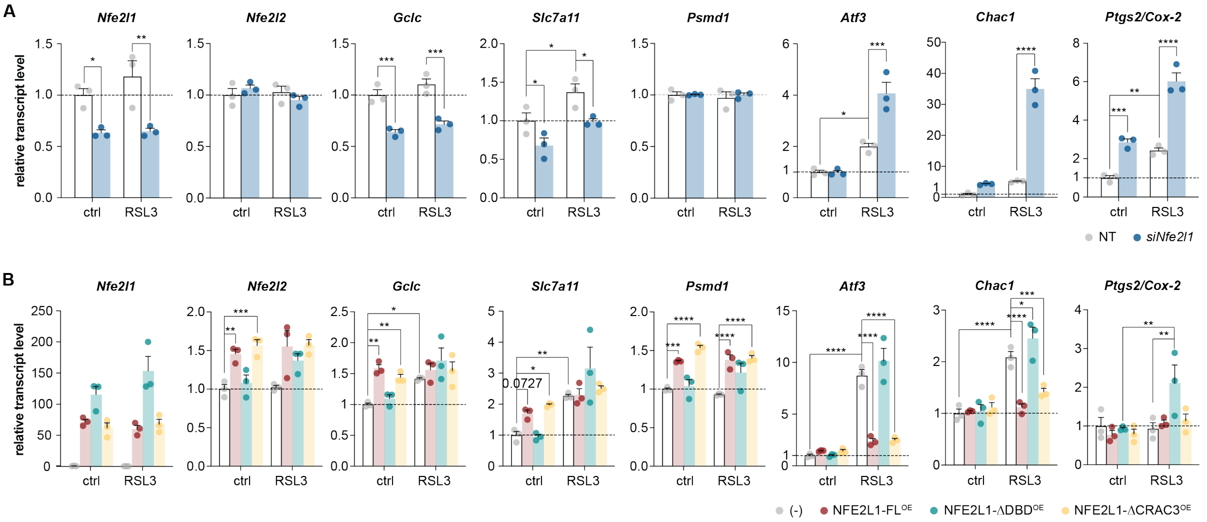


**Supplemental Figure 8. Validation of *Nfe2l1* knockdown and overexpression in 266-6 cells.** (**A**) Gene expression analysis of *Nfe2l1*/2, *Gclc*, *Slc7a11*, *Psmd1*, *Atf3*, *Chac1*, and *Ptgs2/Cox-2* in 266-6 pancreatic acinar cells transfected with non-targeting (NT) or *Nfe2l1*-targeting (si*Nfe2l1*) siRNAs and treated with vehicle control or RSL3 (2 μM) for 3 hours. Expression levels were normalized to *Rplp0* and subsequently to the mean value of NT controls. $n = 3$. * $p < 0.05$, ** $p < 0.01$, *** $p < 0.001$, **** $p < 0.0001$ (two-way ANOVA). (**B**) As in (**A**), but with gene expression analysis in 266-6 pancreatic acinar cells overexpressing full-length (FL), the DNA-binding domain deletion mutant (ΔDBD), or the CRAC3 cholesterol-sensing domain deletion mutant (ΔCRAC3) NFE2L1, compared to empty vector controls (-).

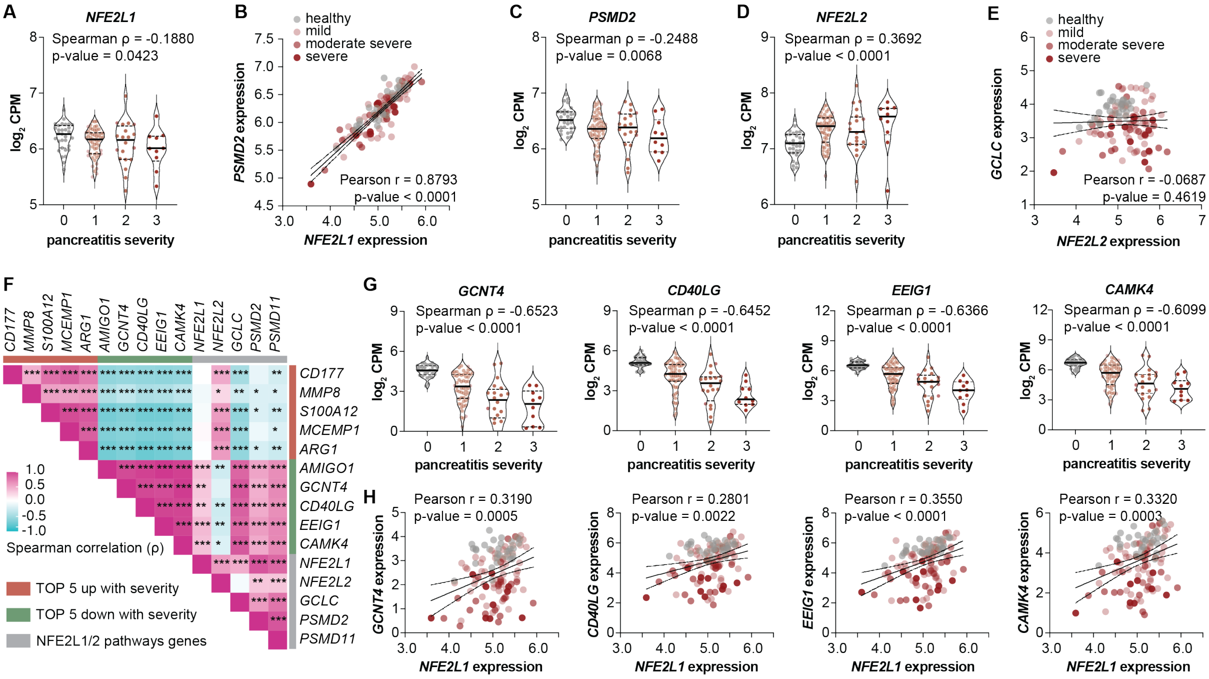


**Supplemental Figure 9. NFE2L1 levels negatively correlates with AP severity in human peripheral venous blood.** (**A**) Correlation between *NFE2L1* expression and AP severity in human peripheral venous blood samples. *NFE2L1* expression is shown as $\log_2$-transformed counts per million (CPM), and AP severity was categorized as follows: 0, healthy; 1, mild AP; 2, moderately severe AP; and 3, severe AP. Correlation was assessed using Spearman's rank correlation coefficient (ρ). Median ± interquartile range are shown. (**B**) Correlation between *PSMD2* and *NFE2L1* expression in human peripheral venous blood stratified by pancreatitis severity. Gene expression values are shown as $\log_2$ (TPM + 1). Correlation was assessed using Pearson's correlation coefficient (r). The straight line represents the simple linear regression fit and curved lines indicate 95% confidence intervals. (**C**) As in (**A**), but with correlation between *PSMD2* expression and AP severity. (**D**) As in (**A**), but with correlation between *NFE2L2* expression and AP severity. (**E**) As in (**B**), but with correlation between *GCLC* and *NFE2L2* expression. (**F**) Pairwise Spearman correlation matrix of selected genes across human peripheral venous blood samples stratified by pancreatitis severity. Genes are grouped as the top 5 upregulated with AP severity (orange), top 5 downregulated with severity (green), and NFE2L1/2 pathway genes (grey). Color intensity reflects Spearman correlation coefficient (ρ), ranging from -1 (cyan) to 1 (magenta). * $p < 0.05$, ** $p < 0.01$, *** $p < 0.001$. (**G**) As in (**A**), but with correlation between AP severity and *GCNT4*, *CD40LG*, *EEIG1*, or *CAMK4* expression, representing the top genes downregulated with pancreatitis severity. (**H**) As in (**B**), but with correlation between *GCNT4*, *CD40LG*, *EEIG1*, and *CAMK4* expression and *NFE2L1* expression.

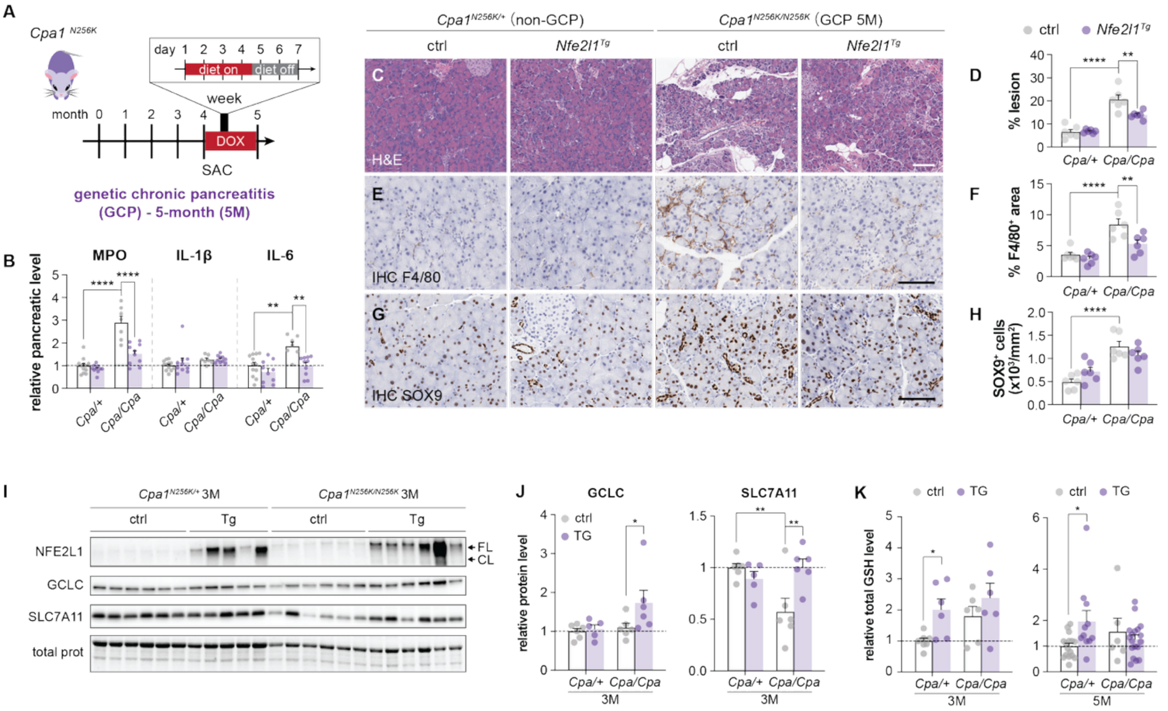


**Supplemental Figure 10. NFE2L1 overexpression ameliorates *Cpa1 N256K*-mediated hereditary chronic pancreatitis.** (**A**) Schematic of the $Cpa1^{N256K}$ genetic chronic pancreatitis (GCP) mouse model and experimental timeline, as in **Fig. 6F** except that DOX-containing diet was administered beginning at 4 months of age, at a time point after the onset of GCP. Mice were sacrificed at 5 months of age. (**B**) Quantification of MPO activity, IL-1β, and IL-6 levels in pancreatic lysates from $Cpa1^{N256K/+}$ or $Cpa1^{N256K/N256K}$ mice with or without *Nfe2l1* Tg overexpression, as in **Fig. 6I** but from 5-month-old mice. Values were normalized to total protein content quantified with BCA and subsequently to the mean value of $Cpa1^{N256K/+}$ controls. $n$ = 7-12. (**C, E, G**) H&E, F4/80, and SOX9 staining, respectively, of pancreatic sections from 5-month-old $Cpa1^{N256K/+}$ and $Cpa1^{N256K/N256K}$ mice with or without *Nfe2l1* Tg overexpression. Scale bar, 100 µm. Quantification of lesion area, F4/80-positive area, and SOX9-positive cell density per area are shown in (**D**), (**F**), and (**H**), respectively. $n$ = 6. (**I**) Immunoblot analysis of NFE2L1, GCLC, and SLC7A11 in 3-month pancreatic lysates from $Cpa1^{N256K/+}$ or $Cpa1^{N256K/N256K}$ mice with or without *Nfe2l1* Tg overexpression, collected as in **Fig. 6G-H**. (**J**) Densitometric analysis of GCLC and SLC7A11 protein levels in (**I**). Raw values were first normalized to total protein and subsequently to the mean value of $Cpa1^{N256K/+}$ controls. $n$ = 5-6. (**K**) Quantification of total glutathione (GSH) levels by DTNB in pancreatic lysates from $Cpa1^{N256K/+}$ or $Cpa1^{N256K/N256K}$ mice with or without *Nfe2l1* Tg overexpression at 3 months ($n$ = 6-7) and at 5 months ($n$ = 6-18). Values were first normalized to total protein quantified with BCA and subsequently to the mean value of the respective control groups.

For all bar charts, two-way ANOVA with Tukey’s multiple comparisons tests were performed, unless otherwise indicated.

### Supplemental methods

**Mouse models.** Unless indicated otherwise, mice were bred and housed in the Harvard T.H. Chan School of Public Health (HSPH) animal facility at 22°C with ad libitum access to water and standard laboratory chow diet (PicoLab Mouse Diet 20 #5058, LabDiet) and a 12 h light/dark cycle (7 am- 7 pm). Mice were group-housed with 2–3 animals per cage and were randomly assigned to experimental groups within genotype. Male mice aged 12–14 weeks were used for all fast-refeeding and pancreatitis studies unless otherwise indicated. Sex and age for each experiment are specified in the corresponding figure legends. Wild-type C57BL/6J mice (stock no. 000664) were purchased from the Jackson Laboratory.

Mice carrying floxed alleles of *Nfe2l1* were generated from $Nfe2l1^{tm1a(EUCOMM)Hmgu}$ ES cells (International Mouse Phenotyping Consortium, http://www.mousephenotype.org/) as described previously (1–3). Mice carrying floxed alleles of *Ddi2* (C57Bl/6N-$Ddi2^{tm1a(EUCOMM)Hmgu}$/Ph were kindly provided by Dr. Inken M. Beck, from the Czech Centre for Phenogenomics, Institute of Molecular Genetics of the ASCR, v.v.i, Prague, Czech Republic. Both the *Nfe2l1* and *Ddi2* conditional alleles used in this study were derived from EUCOMM knockout-first ($^{tm1a}$) alleles by the same Flp-mediated conversion strategy. In brief, mice were bred with *C57BL/6J Flp* recombinase transgenic mice (Jackson Lab), after which the *Flp* transgene was bred out, leaving mice carrying floxed alleles only.

To achieve PAC-specific deletion, $Nfe2l1^{fl/fl}$ mice were crossed with hemizygous mice expressing tamoxifen-inducible Cre under the control of the elastase 1 promoter (*Tg(Cela1-cre/ERT)*) (4), acquired from Jackson Laboratory (stock no. 025736). $Nfe2l1^{fl/+}$*;Tg(Cela1-cre/ERT)* ($Nfe2l1^{\text{PAC}}$ Het) and $Nfe2l1^{fl/fl}$*;Tg(Cela1-cre/ERT)* ($Nfe2l1^{\text{PAC}}$ KO) littermates were used for all loss-of-function comparisons. As detailed below and in Figure S2, $Nfe2l1^{\text{PAC}}$ Het rather than $Nfe2l1^{fl/fl}$ mice were adopted as the control genotype to control for tamoxifen exposure, Cre-ERT expression, and genetic background.

For PAC-specific gain of function, a doxycycline-inducible *Nfe2l1* knock-in line,

*Rosa26(TRE-lox2272 STOP-Nfe2l1)*, was generated for this study (GenOway, Lyon, France) using the *Rosa26* Quick Knock-in platform (project HUS4-Nrf1). The targeting cassette was inserted into intron 1 of the *Gt(ROSA)26Sor* locus and comprises two transcriptional units in opposing orientations (Figure S2A). In the sense orientation, an artificial splice acceptor couples the endogenous, ubiquitously active *Rosa26* promoter to the coding sequence of the third-generation reverse tetracycline-controlled transactivator Tet-On 3G, followed by a bovine growth hormone poly(A) signal and a transcription blocker. In the antisense orientation, a third-generation tetracycline-responsive promoter (*TRE3G*) carrying seven *tetO* repeats drives the murine *Nfe2l1* coding sequence, terminated by a human growth hormone poly(A) signal. A transcriptional STOP cassette of the type described by Lakso et al. (5), together with a PGK-driven neomycin selection cassette, was interposed between the TRE3G promoter and the *Nfe2l1* coding sequence, and was flanked by lox2272, which permits simultaneous Cre-mediated ablation of endogenous *Nfe2l1* and activation of the transgene without interallelic recombination between the two engineered loci. Cre-mediated excision removes approximately 3.0 kb comprising the STOP and neomycin cassettes, juxtaposing the TRE3G promoter directly to the *Nfe2l1* coding sequence and rendering transgene expression doxycycline-dependent. The linearized targeting vector was electroporated into C57BL/6J-isogenic embryonic stem cells, and neomycin-resistant clones were validated by PCR across the 5′ homology arm and by sequencing of the targeted locus. Validated clones (#4-B12 and #4-D10) were injected into blastocysts, and the yielded chimeras were crossed with C57BL/6J wild-type females. When bred to $Nfe2l1^{fl/fl}$*;Tg(Cela1-cre/ERT)* mice and administered both tamoxifen and doxycycline, this model enables PAC-specific ablation of endogenous NFE2L1 together with inducible reconstitution of transgenic NFE2L1 ($Nfe2l1^{\text{PAC}}$ Tg) (Figures S2A-S2B).

$Ddi2^{fl/fl}$ mice were crossed with *Tg(Cela1-cre/ERT)* to generate PAC-specific *Ddi2* heterozygous ($Ddi2^{fl/+}$*;Tg(Cela1-cre/ERT)*) and knockout ($Ddi2^{fl/fl}$*;Tg(Cela1-cre/ERT)*) mice. For in vivo assessment of proteasomal function, $Nfe2l1^{\text{PAC}}$ Het and KO mice were crossed with the *Tg(CAG-Ub*$^{G76V}$*/GFP)* proteasome-reporter line (6). Mice carrying the human hereditary pancreatitis-associated *CPA1* $^{N256K}$ variant ($Cpa1^{N256K/+}$ and $Cpa1^{N256K/N256K}$) were generated and characterized as previously described (7, 8) and were provided by Dr. Miklós Sahin-Tóth (University of California Los Angeles). $Cpa1^{N256K}$ mice were intercrossed with the *Rosa26(TRE-Nfe2l1)* line to permit doxycycline-inducible NFE2L1 reconstitution on the $Cpa1^{N256K}$ background. All genotyping was performed by real-time PCR with specific probes designed for each allele (Transnetyx).

**Human pancreatic resection specimens.** This study used retrospective archival de-identified paraffin embedded blocks. Specimens were selected to exclude PDAC, post neoadjuvant cases, and type 1 and 2 autoimmune pancreatitis. Controls were from uninvolved pancreatic resections and included autopsy specimens. Formalin-fixed, paraffin-embedded pancreatic resection specimens from patients with AP, CP, and histologically normal pancreatic tissue serving as controls were obtained from the Department of Pathology, BIDMC. Specimens were de-identified prior to transfer and analysis. Diagnoses were established by board-certified pathologists based on clinical presentation and histopathological assessment. The number of specimens analyzed per group is indicated in the corresponding figure legends.

**Public human transcriptomic dataset.** Transcriptomic data from human peripheral venous blood were obtained from the publicly available dataset (accession no. GSE194331), originally reported by Nesvaderani et al. (9). The cohort comprised 87 patients with acute pancreatitis, sampled within 24 h of hospital presentation, and 32 healthy controls. Acute pancreatitis severity had been graded in the original study according to the revised Atlanta classification (10) and was treated here as an ordinal variable: 0 (healthy control), 1 (mild AP), 2 (moderately severe AP), and 3 (severe AP). Participant demographic and clinical characteristics are described in the original publication. Two samples were excluded as library-depth outliers prior to analysis: one mild acute pancreatitis case (PANNE056, 47.9 million counts) and one healthy control (HC-036, 32.5 million counts), against a cohort median of 9.1 million counts. The remaining 117 samples (31 healthy, 56 mild, 20 moderately severe, 10 severe) were analysed. Conclusions were unchanged when the excluded healthy control was retained.

**Tamoxifen and doxycycline administration.** Tamoxifen (Sigma-Aldrich) was dissolved in corn oil (Sigma-Aldrich) at 5–20 mg/mL by shaking at 37 °C overnight, protected from light, and stored at 4 °C for no longer than 1 week. Initial characterization using the standard regimen of three intraperitoneal injections of 100 mg/kg revealed significant pancreatic tamoxifen-CreERT toxicity (Figure S2C). The tamoxifen dose was therefore systematically titrated, and a regimen of two intraperitoneal injections of 5 mg/kg administered 48 h apart was adopted for all subsequent in vivo studies, allowing efficient deletion of the target allele with markedly lower doses. All genotypes within a given experiment, including controls, received identical tamoxifen treatment. To enable inducible expression of $\textit{Nfe2l1}^{\text{PAC}}$ Tg, animals were fed a doxycycline-containing chow diet (100 mg/kg diet; Research Diets Inc.). Because the transgenic allele carries its own *Rosa26*-driven Tet-On 3G transactivator, no separate transactivator line was required. The duration of doxycycline feeding for each experiment is specified in the corresponding figure legend.

**Fasting and refeeding.** Mice were fasted for 16 h beginning at 5:00 p.m. with free access to water. Food was then returned at 9:00 a.m. to initiate the refeeding time course. Mice were euthanized by $CO_2$ exposure at the indicated times after food reintroduction. Fasted mice that were not refed served as the 0-h reference group. Blood was collected by cardiac puncture into BD Microtainer tubes (VWR) containing a clot activator and separator gel. Tubes were gently inverted several times and allowed to clot for at least 30 min at room temperature. Serum was then collected from the supernatant after centrifugation at 8,000 × *g* for 5 min and stored at -80°C until analysis. Pancreata were rapidly excised, cleared of adherent fat, weighed, rinsed in ice-cold HBSS, and either snap-frozen in liquid nitrogen for biochemical analyses, fixed for histological analysis as described below, or immersed in RNAlater (MilliporeSigma) for RNA analysis as described below.

For experiments combining fasting-refeeding with pharmacological inhibition of lipid peroxidation, liproxstatin-1 (Selleckchem) was administered as previously described (11, 12). Briefly, liproxstatin-1 was prepared as a 50 mg/mL stock solution in DMSO and diluted to 1 mg/mL in 1× PBS immediately before injection. Liproxstatin-1 was administered intraperitoneally at 10 mg/kg body weight once daily for 2 days before fasting and once immediately before food reintroduction. Control mice received vehicle (1× PBS, 2% DMSO) on the same schedule.

**Caerulein-induced acute pancreatitis**. Male mice (12–14 weeks old) received two tamoxifen injections as described above. On day 0, mice were fasted for 16 h beginning at 5:00 p.m. and then refed for 4 h beginning at 9:00 a.m. on day 1. Mice subsequently received seven hourly intraperitoneal injections of caerulein (50 µg/kg body weight per injection, Selleckchem). Caerulein was prepared as a 10 mg/mL stock solution in DMSO and diluted to 20 µg/mL in sterile PBS immediately before use. Control mice received an equivalent volume of vehicle (1× PBS, 0.2% DMSO) on the same schedule. Serum and pancreata were collected either 8 h after the first caerulein injection on day 1 (CIAP-D1) or 24 h after the first injection on day 2 (CIAP-D2). To assess the fibroinflammatory phase, a separate cohort received seven hourly intraperitoneal injections of caerulein (50 µg/kg) on each of two consecutive days, and samples were collected 48 h after the first injection on day 3 (CIAP-D3). Caerulein working solutions were freshly prepared on each day of administration. Mice were monitored throughout the injection period and at least twice daily thereafter for posture and activity.

**Alcohol/palmitoleic acid-induced acute pancreatitis.** AIAP was induced using the ethanol/palmitoleic acid protocol established by Huang et al. (13) and subsequently optimized by Bruce et al. (14) to minimize collateral organ injury and yield a more pancreas-specific lesion. Mice received a single intraperitoneal injection of 200 µL PBS followed by two hourly intraperitoneal injections of palmitoleic acid (100 µg/kg; Cayman Chemical) and ethanol (0.8 g/kg). A working solution of 0.4 mM palmitoleic acid in ethanol was freshly prepared. Control mice received PBS on the same schedule. Serum and pancreata were collected 24 h after the first injection.

***Cpa1*** $^{\boldsymbol{N256K}}$ **hereditary chronic pancreatitis cohorts.** $Cpa1^{N256K/+}$ and $Cpa1^{N256K/N256K}$ mice (8), with or without the *Rosa26(TRE-Nfe2l1)* transgene, were administered doxycycline (100 mg/kg diet) according to the intermittent regimen described above and in Figure 6F and Figure S10A. Doxycycline treatment was initiated either at 2 months of age, followed by sacrifice at 3 months of age to assess preventive effects, or at 4 months of age, followed by sacrifice at 5 months of age to assess therapeutic effects. Pancreata were divided for immunoblotting, RNA analysis, cytokine and MPO measurements, and histological analysis.

**Isolation, culture, and treatment of primary pancreatic acinar cells.** Primary PACs were isolated by collagenase digestion as described previously (15) with minor modifications. Mice were euthanized by $CO_2$ exposure. The pancreas was rapidly dissected and placed into ice-cold 1× HBSS (Gibco). In a sterile hood, adherent adipose tissue was removed, and the pancreas was minced. Tissue was pelleted at 450 × g for 2 min, resuspended in freshly prepared collagenase IA-based digestion buffer (200 U/mL collagenase IA, Sigma-Aldrich; 0.25 mg/mL soybean trypsin inhibitor, Gibco; in 1× HBSS containing 10 mM HEPES, Gibco), and transferred to a 25 $cm^2$ flask. Digestion proceeded for 20–30 min at 37°C, with mechanical dissociation every 5–10 min by trituration through serological pipettes of decreasing bore (25, 10, and 5 mL) and monitored by the turbidity of the suspension and the size of the remaining fragments. An equal volume of cold wash buffer (5% FBS, Atlanta Biologicals, in 1× HBSS containing 10 mM HEPES) was then added to stop the digestion, and acini were pelleted and washed three further times in cold wash buffer at 450 × g for 3 min. Acini were resuspended in 37°C-warmed complete primary PAC culture medium (Gibco Waymouth's medium supplemented with 2.5% FBS, 1× Antibiotic-Antimycotic, 0.25 mg/mL soybean trypsin inhibitor, 25 ng/mL recombinant murine EGF, R&D Systems, and 5 µg/mL insulin, Sigma-Aldrich), filtered through a 100 µm strainer, and plated on uncoated culture plates (1 pancreas to 2 × 10 cm plates). Non-acinar cells were allowed to attach to the uncoated surface for 6 h at 37 °C in 5% $CO_2$; acinar cells remaining in suspension were then counted and re-plated onto collagen I-coated plates at a density of $5 \times 10^5$/mL, and allowed to attach overnight before treatment.

For transduction of primary PACs, adenoviruses encoding LacZ, full-length murine NFE2L1 (NFE2L1-FL), or the N-terminally truncated, transcriptionally active form of NFE2L1 (NFE2L1-CL, corresponding to residues 105-741 a.a. and referred to as Nrf1-ΔN in primary records) were generated by Vector BioLabs and purified by CsCl gradient centrifugation; titers were determined by plaque assay. Adenovirus was added to collagen I-attached PACs one day after re-plating at 100 PFU/cell, and 4-hydroxytamoxifen (4-HT, ready-made solution in ethanol, Sigma-Aldrich) was added to all wells at 1 µg/mL final concentration on the following day. Medium was replaced with fresh complete Waymouth's medium 24 h after 4-HT addition, and cells were harvested the next day for immunoblotting and RNA sequencing. Transduction efficiency and expression of each construct were confirmed by immunoblotting and RT-qPCR.

For secretagogue stimulation, PACs were treated with caerulein (Selleckchem), carbachol (Calbiochem), or an equivalent volume of vehicle for the indicated durations. Conditioned media were collected, cleared by centrifugation at 500 × g for 5 min at 4°C, and stored at -80°C. Cell lysates were prepared in parallel for protein normalization, immunoblotting, RT-qPCR, and GSH measurement.

**Culturing of 266-6 cells and siRNA-mediated knockdown.** The murine PAC cell line 266-6 (ATCC) was cultured in collagen I-coated plates with DMEM containing 4.5 g/L glucose, 4 mM L-glutamine (Gibco) supplemented with 10% FBS and 100 U/mL penicillin-streptomycin at 37 °C in 5% $CO_2$. For ferroptosis and NFE2L1 activation experiments, cells were switched to DMEM containing 1 g/L glucose with the same supplements 24 h prior to treatment. For knockdown of *Nfe2l1*, cells were seeded at $2 \times 10^5$/mL density per well into collagen I-coated 96-well plates, or into 12-well plates for validation of knockdown efficiency, and transfected on the day of seeding with Lipofectamine RNAiMAX (Invitrogen) according to the manufacturer's instructions. Murine *Nfe2l1* was targeted with a Silencer Select pre-designed siRNA (Ambion/Thermo Fisher Scientific, sense 5'-GGCGUGAGGUUUUUGACUAtt-3', antisense 5'-UAGUCAAAAACCUCACGCCca-3'), and a non-targeting ON-TARGETplus pool (Dharmacon, cat. no. D-001810-10-20; 5'-UGGUUUACAUGUCGACUAA-3', 5'-UGGUUUACAUGUUGUGUGA-3', 5'-UGGUUUACAUGUUUUCUGA-3', 5'-UGGUUUACAUGUUUUCCUA-3') served as the negative control. For each transfection, siRNA and Lipofectamine RNAiMAX were separately diluted in Opti-MEM (reduced serum medium, GlutaMAX supplement, Gibco), combined, incubated for 15 min at room temperature, and added to the seeded cells, giving a final siRNA concentration of 75 nM. Medium was changed to low-glucose DMEM 48 h after transfection, and assays were performed 24 h thereafter. Knockdown efficiency was verified by immunoblotting and RT-qPCR.

**Cloning and generation of stable 266-6 cell lines.** Coding sequences for full-length murine NFE2L1 (NFE2L1-FL) and for deletion mutants lacking the DNA-binding domain (ΔDBD; residues 608–741) or the previously reported cholesterol recognition motif (ΔCRAC3; residues 191–199) (2) were amplified by Phanta Flash DNA polymerase (Vazyme) and cloned into pSBbi-BP backbone (Addgene) with NEBuilder HiFi DNA Assembly kit (NEB). All constructs were verified by Sanger sequencing (Genewiz) across the full insert. Stable 266-6 lines were generated using the Sleeping Beauty transposon system as previously described (16, 17). Cells were co-transfected with the transposon donor plasmid and the transposase-encoding plasmid pTS395-PhCMV-SB100 (Addgene) using Fugene 4K (Promega) following the standard protocol, and stable integrants were selected with 2 µg/mL puromycin (Invivogen) for at least 7 days. Control lines were generated in parallel with the corresponding pSBbi-BP empty backbone. Expression of each construct was confirmed by immunoblotting.

**Cell death and rescue experiments.** Ferroptosis was induced with the GPX4 inhibitor RSL3 (Selleckchem), prepared as stock solutions (10 mM) in DMSO and diluted into culture medium immediately before use. For dose-response experiments, RSL3 was added as a nine-point, two-fold serial dilution series from 100 µM, with vehicle-treated wells as the reference, and 266-6 cells were treated for 6 h, whereas primary PACs were treated for 16 h. Where specified, cells were co-treated with the radical-trapping antioxidant liproxstatin-1 (5 µM; Selleckchem), the necroptosis inhibitor necrostatin-1 (10 µM; Selleckchem), or the pan-caspase inhibitor Z-VAD-FMK (20 µM; MedChemExpress), pre-treated for 24 h with the glutamate-cysteine ligase inhibitor L-buthionine sulfoximine (L-BSO, 1 mM; Selleckchem) (18), or pre-treated for 16 h with cell-permeable glutathione ethyl ester (GSHee, 10 mM; MedChemExpress). Rotenone (Sigma-Aldrich), staurosporine (Selleckchem), and hydrogen peroxide (Sigma-Aldrich) were used as mechanistically distinct cytotoxic agents to assess the specificity of NFE2L1-conferred protection. Cell viability was assessed with Cell Counting Kit-8 (WST-8/CCK-8, Abcam), which reports the reduction of the tetrazolium salt WST-8 by NAD(P)H-dependent cellular dehydrogenases. After the above drug treatment, 10 µl CCK-8 reagent was added directly to each well and plates were incubated for 4 h or overnight at 37°C, after which absorbance at 450 nm was recorded on a FlexStation 3 microplate reader (Molecular Devices). The mean absorbance of cell-free blank wells was subtracted from all values. Viability was then expressed as a percentage of vehicle-treated controls within each genotype, siRNA, or stable cell group. $IC_{50}$ values were derived from four-parameter logistic curve fits to the nine-point RSL3 dilution series in GraphPad Prism 11.

**Fatty acid supplementation.** Fatty acid supplementation was performed as described previously (17). Stock solutions of each fatty acid were prepared at 200 mM in absolute ethanol and diluted immediately into complete culture medium pre-warmed to 60°C to ensure dispersion; vehicle-treated cells received an equivalent volume of ethanol. 266-6 cells were treated with 500 µM of each fatty acid for 3 h unless otherwise indicated in the figure legends. All fatty acid working solutions were prepared fresh and protected from light and air, and polyunsaturated species were handled under argon to limit autoxidation.

**RNA isolation and quantitative PCR.** For isolating RNA from the pancreas, upon resection, 20–30 mg of the middle pancreatic segment was transferred into 500 µL of ice-cold RNA*later* (MilliporeSigma) and kept at 4°C for 24 h; the RNAlater was then aspirated, and the tissue was snap-frozen and stored at -80°C until extraction. All subsequent steps were performed at 4°C using RNase-free consumables. Tissue was homogenized in 1 mL QIAzol (Qiagen) with a TissueLyser (Qiagen), and pelleted at 15,000 × g for 10 min. RNA was extracted from 800 µL of the supernatant with the Direct-zol RNA MiniPrep Plus kit (Zymo) according to the manufacturer’s protocol. RNA was eluted and quantified by NanoDrop (Thermo Scientific), and, where indicated, assessed for integrity on a 1% agarose gel. For cultured cells, 500 µL QIAzol was used to extract RNA from one well of a 12-well plate. One microgram of total extracted RNA was reverse transcribed with iScript RT Supermix (Bio-Rad). Quantitative PCR reactions of 10 µL, each containing 4 µL cDNA (diluted to 1.25 ng/µL), 5 µL PowerUp SYBR Green Master Mix (Applied Biosystems), and 1 µL of pooled forward and reverse primers (5 µM each), were prepared in 384-well plates and run on QuantStudio 7 Flex PCR system (Applied Biosystems). Primer sequences are listed in the supplemental table S1. At least one housekeeping gene was included on every plate to permit comparison across plates. Relative expression was calculated by the $\Delta\Delta Ct$ method with *Rplp0* as the housekeeping gene and is presented as fold change relative to the mean of the designated control group. Each sample was run in technical duplicate.

**RNA sequencing and transcriptomic analysis.** Quality control, library construction and sequencing were performed by BGI Tech Solutions (Hong Kong) with isolated RNA from the above procedures. Twelve libraries were sequenced, comprising four groups of three biological replicates each: wild-type PACs transduced with LacZ, and KO PACs transduced with LacZ, NFE2L1-FL, or NFE2L1-CL. RNA concentration, RIN value, 28S/18S ratio and fragment length distribution were assessed on an Agilent 2100 Bioanalyzer using the RNA 6000 Nano Kit. Poly(A)-containing mRNA was purified with poly-T oligo-attached magnetic beads, fragmented, and reverse-transcribed with random primers. Fragments were A-tailed, ligated to adapters, purified, and enriched by PCR. cDNA nanoballs were sequenced as 100 bp paired-end reads on the DNBSEQ-G400 platform. Reads mapping to rRNA were removed, and the remaining raw reads were filtered with SOAPnuke v1.5.2 to discard adapter-containing reads. Clean reads were aligned to the *Mus musculus* reference genome (mm9) with HISAT2 v2.0.4. Clean reads were further aligned to the reference transcriptome with Bowtie2 v2.2.5, and gene-level read counts were estimated with RSEM v1.2.12. Differential expression analysis was performed on read counts with DESeq2 (v1.42.0) in R (v4.3.3), retaining genes with $\geq 10$ reads in $\geq 3$ samples (13,449 genes). Differences between wild-type and KO PACs were tested across all samples, whereas the effects of NFE2L1-FL or NFE2L1-CL re-expression were tested within KO samples, pairing each treatment with LacZ control cells from the same PAC preparation. Statistical significance was assessed by the Wald test, and $p$-values were adjusted by the Benjamini–Hochberg method. NFE2L1-dependent downregulated genes were defined by 1) $\log_2$ fold change $< -0.5$ and $p < 0.05$ in KO + LacZ versus wild-type + LacZ, 2) $\log_2$ fold change $> 1$ and $p < 0.05$ in KO + NFE2L1-CL versus KO + LacZ, and 3) $\log_2$ fold change $\geq -0.5$ in KO + NFE2L1-CL versus wild-type + LacZ, corresponding to restoration to within ~1.4-fold of wild-type levels or above (Supplemental table S2). NFE2L1-dependent upregulated genes were defined reciprocally. For individual genes, DESeq2-normalized counts were expressed relative to the mean of wild-type controls. KEGG pathway enrichment analysis of NFE2L1-dependent downregulated genes was performed with Enrichr (19–21) against the KEGG

2026 library, using Fisher's exact test with Benjamini–Hochberg correction. Volcano plots, Venn diagrams, principal component plots, and heatmaps were generated with ggplot2 and ComplexHeatmap. Raw and processed sequencing data have been deposited at the NCBI Gene Expression Omnibus (GEO) under accession number GSE355896.

**Western blotting.** Snap-frozen pancreata (~50 mg) were homogenized in 1 mL 1× RIPA lysis buffer (20 mM Tris-HCl pH 7.5, 150 mM NaCl, 1 mM EDTA, 1 mM EGTA, 1% NP-40, 1% sodium deoxycholate, 30 mM NaF, 2.5 mM sodium pyrophosphate, 1 mM β-glycerophosphate) freshly supplemented with protease inhibitor cocktail (Sigma-Aldrich, P8340; 1:100) and 1 mM $Na_3VO_4$ (NEB) using a TissueLyser. Cultured cells were lysed directly in the same buffer. Lysates were centrifuged at full speed for 15 min at 4°C until a clear supernatant was obtained, and protein concentration was determined by bicinchoninic acid (BCA) assay (Thermo Scientific). Protein samples from pancreata were then adjusted to 2 mg/mL final protein concentrations in 1× Laemmli Sample Buffer (Bio-Rad) with 2.5 % 2-mercaptoethanol (Sigma-Aldrich), and protein samples from cultured cells were adjusted to 0.5 – 1 mg/mL final protein concentration. Samples were resolved on 4–20% Criterion TGX Stain-Free midi protein gels (Bio-Rad) in 1× Tris/glycine/SDS running buffer (Bio-Rad), at 200 V constant voltage for 40–45 min. Stain-free gels were activated for 45 sec on a ChemiDoc MP imaging system (Bio-Rad) before transfer. Proteins were transferred onto nitrocellulose membranes using the Trans-Blot Turbo system with the RTA Transfer Kit (Bio-Rad) and 1× Trans-Blot Turbo transfer buffer, applying the preset program for high-molecular-weight midi gels (25 V, 2.5 A, 10 min). β-tubulin was used as the loading control only for fast-refeeding experiments and for in vitro cultured cells, as we noticed that caerulein or pancreatitis induction impacts β-tubulin levels. Instead, total protein was imaged on the membrane by stain-free detection and served as the loading control for pancreatitis models and for ex vivo experiments involving caerulein treatment. Membranes were blocked in 5% blotting-grade milk (Bio-Rad) for 60 min at room temperature, incubated overnight at

4°C with primary antibodies diluted in 1% milk, washed four times in TBST for 10 min each, incubated with HRP-conjugated secondary antibodies (1:5,000) in 1% milk for 1 h at room temperature, and washed a further four times in TBST. Signals were developed with SuperSignal West Pico PLUS, Femto, or Atto chemiluminescent substrate (Thermo Fisher Scientific), selected according to target abundance, and imaged on the ChemiDoc MP system. All antibodies, dilutions, and catalog numbers are listed in the key resources table. Densitometry analysis was performed in Image Lab v6.1.0 (Bio-Rad); raw values were normalized first to total protein or β-tubulin and subsequently to the mean of the designated control group, as specified in each figure legend. The ratio of cleaved to full-length NFE2L1 (CL/FL) was calculated from the densitometric values of the two bands within the same lane.

**Subcellular fractionation.** Cytosolic and nuclear fractions were prepared from freshly harvested pancreata using NE-PER Nuclear and Cytoplasmic Extraction Reagents (Thermo Scientific) following the standard protocol. Fraction purity was verified by immunoblotting for HP1BP3 (nuclear) with an in-house antibody (22), and β-tubulin (cytosolic). Nuclear NFE2L1 was expressed as a percentage of total NFE2L1 detected in the nuclear and cytosolic fractions combined, with equal fractional volumes loaded.

**Proteasome activity assays.** Proteasomal chymotrypsin-like, caspase-like, and trypsin-like activities were measured using the fluorogenic 7-amino-4-methylcoumarin (AMC)-conjugated peptide substrates Suc-LLVY, Z-LLE, and Boc-LRR, respectively, with Proteasome Activity Fluorometric Assay Kit II (UBPBio) according to the standard protocol. Native lysates were prepared in 40 mM Tris pH 7.2, 50 mM NaCl, 2 mM beta-ME, 2 mM ATP, 5 mM $MgCl_2$, 10% glycerol without protease inhibitors. Protein concentration was determined by BCA assay and equal total protein input (0.8 mg/mL final) was used for each reaction. Samples were assembled in the provided assay buffer with 1× AMC-conjugated substrates in black 96-well plates, and AMC fluorescence (Ex/Em 360/460 nm) was monitored at 37 °C for 15 min on a FlexStation 3 microplate reader. Reactions containing 100 µM MG132 (Sigma-Aldrich) were run in parallel for each sample, and the corresponding fluorescence was subtracted to remove non-proteasomal activity. The slope of the linear portion of each kinetic trace was calculated to reflect proteasomal activity and was normalized to the mean of vehicle-treated controls.

**Amylase, MPO activity, and ELISA.** Amylase activity in serum and in conditioned media from primary PACs was measured with the EnzChek Ultra Amylase Assay Kit (Invitrogen), which reports the de-quenching of BODIPY FL dye upon amylase-mediated digestion of the DQ starch substrate. Samples were diluted in 1× reaction buffer (50 mM MOPS, pH 6.9) and combined with DQ starch substrate in black 96-well microplates. After incubation for 30 min at room temperature, protected from light, fluorescence was recorded on a FlexStation 3 microplate reader (Ex/Em 488/525 nm), and the fluorescence of no-enzyme blanks was subtracted. Activity was interpolated from a standard curve of *Bacillus* sp. α-amylase (Sigma-Aldrich) spanning 0–50 mU/mL. Samples and standards were all prepared in triplicate. Amylase secretion from primary PACs in the conditioned media was normalized by total protein concentration of culture cells determined by BCA assay. Note that amylase activity decays within hours in diluted samples kept at 4°C; all samples were therefore kept frozen until assayed.

MPO activity in pancreatic lysates was measured with the EnzChek Myeloperoxidase Activity Assay Kit (Invitrogen). Snap-frozen tissues were lysed in 1× RIPA buffer containing protease inhibitors, and protein concentration was determined by BCA assay for normalization. Lysates were diluted in 1× PBS, and 50 µL of each diluted sample or standard was combined with 50 µL of 2× Amplex UltraRed working solution containing 10 µM $H_2O_2$ in 1× PBS. After incubation for 30 min at room temperature, protected from light, fluorescence (Ex/Em 530/590 nm) was recorded, the fluorescence of no-enzyme controls was subtracted, and MPO concentrations were interpolated from a standard curve using human leukocyte myeloperoxidase (Sigma-Aldrich) spanning 0–200 ng/mL. It is important to note that MPO activity must be measured freshly; freeze-thawing drastically decreases MPO activity in both pancreatic samples and standards.

4-HNE protein adducts in pancreatic lysates were quantified by competitive ELISA (Abcam) according to the manufacturer's instructions. IL-6, IL-1β, TNF-α, and MCP-1 concentrations in serum, pancreatic lysates, and conditioned media were determined by R&D mouse ELISA kits following the manufacturer's protocols. Values from tissue lysates and conditioned media were normalized to total protein determined by BCA.

**Glutathione quantification.** Glutathione from primary PACs was measured by LC-MS as previously described (23), and reduced glutathione was protected by derivatization with excess N-ethylmaleimide (NEM) during extraction. Briefly, primary PACs in 12-well plates were washed twice with ice-cold PBS and extracted with 500 µL of extraction buffer (80% methanol/20% water, 25 mM NEM, 10 mM ammonium formate, pH 7.0) per well. Plates were agitated on an orbital shaker for 15 min, extracts were cleared by centrifugation at maximum speed for 10 min, and supernatants were dried in a vacuum concentrator for 3–4 h. Dried metabolites were reconstituted in 50 µL HPLC-grade water, and 5–10 µL was injected for analysis. Standards comprising reduced glutathione, NEM-derivatized reduced glutathione, and NEM alone were prepared in parallel. Metabolite extracts were analyzed on a quadrupole-Orbitrap mass spectrometer coupled to hydrophilic interaction chromatography (HILIC). Chromatographic separation was achieved on an XBridge BEH Amide XP column (2.5 µm, 2.1 mm x 150 mm) fitted with a guard column (2.5 µm, 2.1 mm x 5 mm) (Waters). Mobile phase A was water:acetonitrile (95:5) and mobile phase B was water:acetonitrile (20:80), both containing 10 mM ammonium acetate and 10 mM ammonium hydroxide. The linear elution gradient was 100% B from 0 to 3 min, 90% B from 3.2 to 6.2 min, 80% B from 6.5 to 10.5 min, 70% B from 10.7 to 13.5 min, 45% B from 13.7 to 16 min, and 100% B from

16.5 to 22 min, at a flow rate of 0.3 mL/min. The autosampler was held at 4°C, the column at 30°C, and the injection volume was 5 µL. The needle was washed between samples with acetonitrile:methanol:water (4:4:2, v/v/v). Mass spectrometry was performed on an Orbitrap Exploris 480 instrument (Thermo Fisher Scientific). For MS1 acquisition, the instrument scanned from 70 to 1,000 m/z with polarity switching at a resolution of 120,000 for all experimental samples. Source parameters were: sheath gas, 50; auxiliary gas, 10; sweep gas, 1; spray voltage, 3.5 kV (positive) and 2.5 kV (negative); ion transfer tube temperature, 320°C; and vaporizer temperature, 300°C. MS1 raw data files were converted to mzXML with msconvert and imported into El-MAVEN (Elucidata) for targeted metabolomics. Metabolites were identified based on accurate mass and retention time against an in-house library, and NEM-glutathione and GSSG were quantified against the standards described above. Peak areas were normalized to total ion counts and subsequently to the mean of the designated control group.

For pancreatic tissue, total glutathione was quantified with the Glutathione Assay Kit (Cayman Chemical). Briefly, snap-frozen pancreata were homogenized in cold MES buffer, homogenates were cleared by centrifugation, and supernatants were deproteinated with metaphosphoric acid. Triethanolamine was added to the deproteinated supernatant and vortexed immediately to raise the pH before assay. Reactions were assembled according to the manufacturer's instructions, absorbance was read at 405 nm on a plate reader, and total glutathione was interpolated from a standard curve prepared with the supplied GSSG standard. Values were normalized to total protein determined by BCA assay on parallel aliquots and subsequently to the mean of the designated control group.

**Histology, IHC and immunofluorescence.** Pancreata were fixed in 10% zinc-formalin (Fisher Scientific) for 24 h at room temperature and transferred to 70% ethanol for preservation. Pancreata from four to eight mice of confirmed genotype were placed into a single cassette, and fixed tissue was processed, paraffin-embedded, and sectioned at 4 µm at HistoWiz Inc., where sections were stained with hematoxylin and eosin (H&E) and picrosirius red on an automated stainer. One section per sample was stained for each modality. Whole slide brightfield images were acquired at HistoWiz using a slide scanner at 40×, and all images within an experiment were acquired with identical exposure and gain settings.

IHC on mouse tissues was also performed at HistoWiz Inc. from the paraffin blocks described above. Slides were dewaxed in xylene and graded alcohols, and heat-induced epitope retrieval (HIER) was performed. Sections were incubated with primary antibodies against CD45, F4/80, and SOX9, followed by 3,3'-diaminobenzidine (DAB) as chromogen and haematoxylin as counterstain. The whole stained slides were scanned at 40×.

IHC on human pancreatic specimens was performed at Histology Services Limited (Millis, MA), operated by HT (ASCP)-certified histotechnologist Teri Bowman. A tissue microarray was constructed by sampling duplicate 0.2 cm cores from each specimen representing the affected parenchyma region, while avoiding areas of extensive fat or fibrosis. Sections were stained for 4-HNE (1:1000, R&D Systems) or PSMD2 (1:1000, Abcam) following HIER with 10 mM sodium citrate, pH 6.0. Staining was carried out on the Leica Bond III automated platform with DAB as chromogen and haematoxylin as counterstain. A known tissue-positive control was included with every batch.

Immunofluorescence staining of paraffin sections was performed in-house. Deparaffinization and HIER were performed at the same time using One-step Dewaxing/Antigen Retrieval Buffer (Elabscience). Briefly, slides with the sections were microwaved in the buffer at medium-low power for 20–30 min, rinsed under cold running water, and washed twice in PBS for 10 min. Tissue sections were circumscribed with an ImmEdge pen, and permeabilized with 1× PBS, 0.1% Triton X-100 for 10 min at room temperature, followed by 2× washes with 1× PBS, 0.1% Tween 20. Sections were then blocked with serum-free Dako protein block (Agilent) for 30 min at room temperature in a humidified chamber. Primary and secondary antibodies were diluted in Dako antibody diluent (Agilent) and applied at 200 µL per slide: rabbit anti-TCF11/NFE2L1 (1:200, Cell Signaling Technology), AF488-conjugated rat anti-E-cadherin/CD324 (1:200, eBioscience), AF568-conjugated mouse anti-4-HNE (1:200, R&D Systems) prepared with Lightning-Link conjugation kit (Abcam), rabbit anti-GCLC (1:200, Proteintech), goat AF488-conjugated anti-rabbit IgG (1:500, Abcam), goat AF647-conjugated anti-rabbit IgG (1:500, Invitrogen). Antibodies were all incubated overnight at 4°C in the dark, and washed three times in 1× PBS, 0.1% Tween 20 for 10 min each. To reduce lipofuscin-like autofluorescence, sections were treated with 10 mM $CuSO_4$/50 mM $NH_4Cl$ for 10 min and rinsed briefly three times in PBS. Slides were mounted in VECTASHIELD Vibrance Antifade Mounting Medium with DAPI (Vector Laboratories) and stored at 4 °C in the dark until imaging. Images were acquired on a Nikon Ti-E inverted microscope (Nikon Instruments) fitted with a Yokogawa CSU-X1 spinning-disk confocal unit (Andor Technology) and a Zyla sCMOS camera, using 60× or 100× Plan Apo objectives. Acquisition parameters, shutters, filter positions, and focus were controlled through NIS-Elements software. All images within an experiment were acquired with identical exposure, gain, and laser-power settings. $\textit{Nfe2l1}^{\text{PAC}}$ KO and Tg tissues were used in parallel to confirm antibody specificity.

**Image quantification.** All image quantification was performed in QuPath v0.4.3. For mouse tissue, the entire pancreatic section was analyzed for each sample rather than selected fields. Parenchymal and interstitial compartments in H&E-stained samples were separated with the pixel classifier module using the red channel, and non-parenchymal interstitial lesion area is reported as a fraction of total pancreatic area. CD45-, F4/80-, and picrosirius red-positive areas were likewise determined with the pixel classifier module, trained on the DAB or the red channel as appropriate for each stain, and are reported as a fraction of total pancreatic area. SOX9-positive cells were identified with the positive cell detection module and are reported as positive nuclei per unit pancreatic area. Eosin intensity, used as an index of zymogen granule content, was measured with the intensity feature module on each cropped pancreatic section. For human tissue microarray cores, parenchymal area was first delineated in each core with the pixel classifier module using average channel intensity, so that adipose and fibrotic regions, which would otherwise confound interpretation, were excluded from the measurement. DAB intensity was then quantified within the cropped parenchymal area of each core, and the values from the duplicate cores representing the same specimen were averaged. Classifiers were trained on three representative sections, and the threshold was applied unchanged across all samples within an experiment. Background-subtracted average fluorescence intensity for NFE2L1 and GCLC was quantified within parenchymal regions, with background defined as the mean intensity of secondary-antibody-only control regions.
